# Nuclear TSC2 functions as a transcription factor to repress miR-6880-5p in Oral Squamous Cell Carcinoma

**DOI:** 10.64898/2026.12.23.776348

**Authors:** Mukund Kumar, Sakshi Gupta, Arun Kumar

## Abstract

The PI3K-AKT-MTOR signalling pathway is a central regulator of multiple cellular processes, including cell survival, protein synthesis, ribosome biogenesis, and autophagy. The TSC complex, composed of TSC1, TSC2, and TBC1D7, negatively regulates the PI3K-AKT-MTOR pathway in the cytoplasm by stimulating the GTPase activity of RHEB, thereby converting active GTP-bound RHEB to its inactive GDP-bound form and suppressing MTORC1 activation. In addition to this canonical cytosolic function, TSC2 has been shown to perform non-canonical functions in a variety of cellular compartments, including the nucleus. It has been shown earlier that TSC2 functions as a transcription factor and inhibits the expression of the oncogene *EREG*. In the present study, we have demonstrated that TSC2 binds directly to the promoter of the *NCOR2* (nuclear co-repressor 2) and suppresses the transcription of *NCOR2* and its intronic miR-6880-5p. In addition, we have shown that the miR-6880-5p targets the 3’UTR of *ARF3* and regulates the expression of ARF3 at the mRNA and protein levels. Further, miR-6880-5p promotes cell proliferation, anchorage-independent growth, and inhibits apoptosis of OSCC (oral squamous cell carcinoma) cells via targeting of *ARF3*. Moreover, TSC2 indirectly promotes ARF3 expression by repressing miR-6880-5p expression, and thus establishing a novel TSC2/miR-6880-5p/ARF3 regulatory axis in OSCC. Functionally, miR-6880-5p enhances, whereas ARF3 inhibits, the PI3K-AKT-MTOR signalling. The inhibition of AKT increases the nuclear localization of TSC2 and thereby supresses the expression of miR-6880-5p. Finally, we have shown that TSC2-mediated regulation of miR-6880-5p or ARF3 is MTORC1-independent.

**Graphical Abstract: The proposed mechanism of TSC2-mediated transcriptional repression of miR-6880-5p.:** 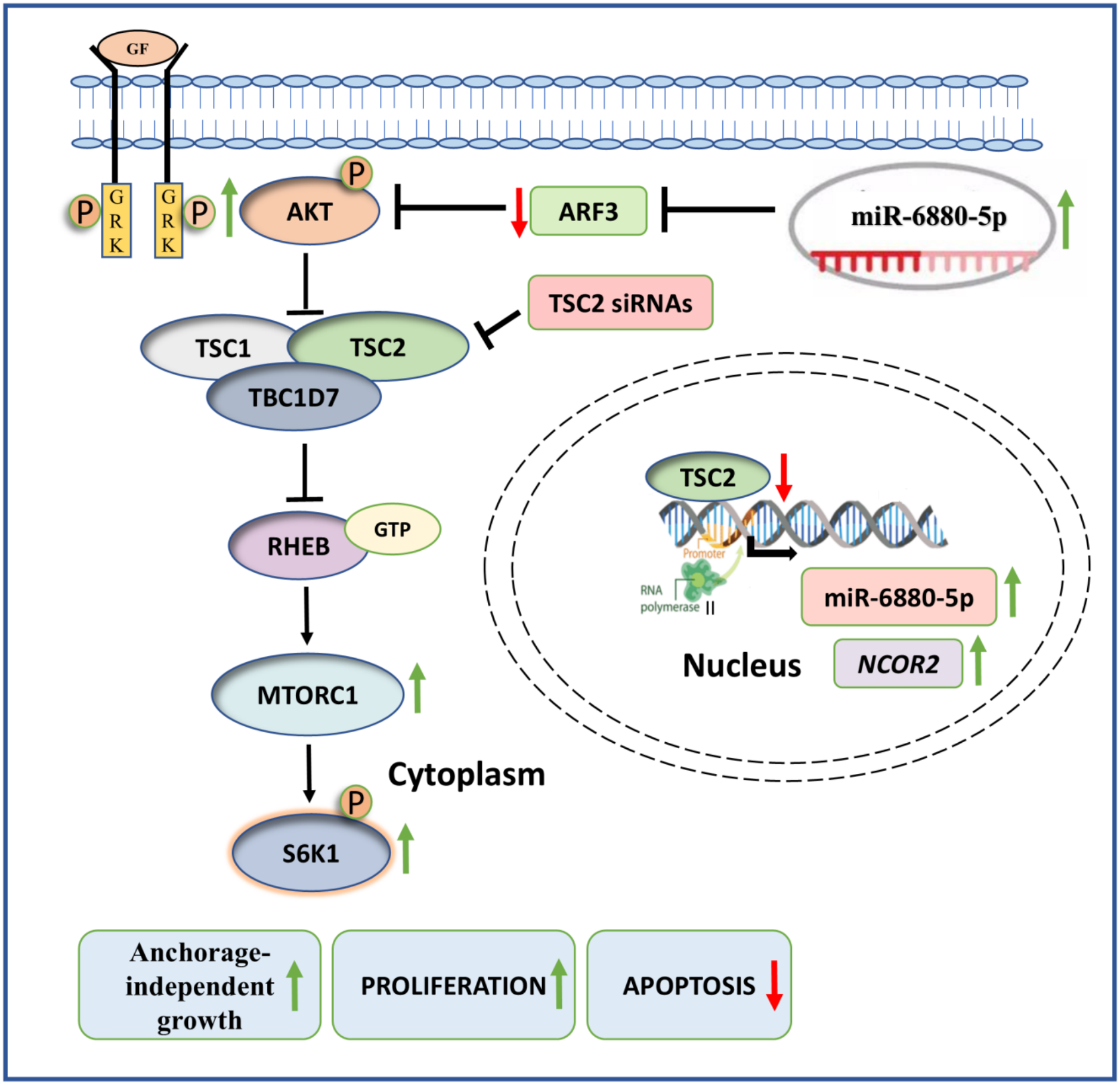

siRNA-mediated knockdown of TSC2 results in reduced nuclear localization of TSC2, leading to transcriptional de-repression of *NCOR2* and miR-6880-5p. Increased miR-6880-5p levels suppress its target ARF3, thereby abolishing ARF3-mediated inhibition of AKT in the cytoplasm. Consequently, activation of the PI3K-AKT-MTOR pathway promotes proliferation and anchorage-independent growth, accompanied by reduced apoptosis in OSCC cells. *Abbreviations*: GF, Growth factor; GRK, Growth factor receptor kinase; AKT, AK strain transforming ; PI3K, Phosphatidylinositol 3-kinase; TSC1, Tuberous sclerosis complex 1; TSC2, Tuberous sclerosis complex 2; TBC1D7, Tre2-Bub2-CDC16 domain family member 7; RHEB, Ras homolog enriched in brain; GTP, Guanosine tri phosphate; MTORC1, Mechanistic target of rapamycin kinase complex 1; ARF3, ADP-ribosylation factor 3; NCOR2, Nuclear receptor corepressor 2 and, S6K1, p70 ribosomal protein S6 kinase 1.

## Introduction

PI3K-AKT-MTOR pathway is central regulator of various biological processes including ribosome biogenesis, 5’cap-dependent translation of mRNA, and autophagy (1, 2). In this signalling cascade Tuberous sclerosis complex (TSC), consists of TSC1, TSC2, and TBC1D7 regulates this pathway negatively (3). In this signalling pathway, TSC2 as a tumour suppressor, acts to inhibit the activation of RHEB. This suppression causes the inhibition of RHEB, and thus its ability to activate the MTORC1 kinase (4, 5). The loss of function mutations in *TSC1* and *TSC2* has been genetically linked with an autosomal dominant genetic disease called tuberous sclerosis complex (TSC) (6). This disease is characterised by the development of numerous non-cancerous lesions termed as ‘hamartomas’ in the various parts of the body including brain, skin, kidney, heart, lungs, and eyes (6). Structurally, TSC2 comprises several distinct regions: a leucine zipper region located near the amino terminus (amino acids, 75-107), two coil-coiled domains (amino acids, 346-371 and 1008-1021), two transcription activation domains known as TAD1 (amino acids, 1163-1259) and TAD2 (amino acids, 1690-1743), a conserved GAP (GTPase activating protein) homology region (amino acids, 1517-1674), and a nuclear localization signal positioned near the carboxyl terminus (amino acids, 1743-1755) (7). The NLS confers the nuclear entry of TSC2 in a sequence dependent manner. The nuclear localization of TSC2 has been confirmed by the fusion of GFP signal to its NLS domain which showed to be enhanced by the deletion of its N terminus deletion (8).

In addition to its canonical cytoplasmic function, TSC2 has been shown to localize in multiple cell organelles, such as the nucleus, mitochondria, lysosome and Golgi apparatus (7, 9–11). The presence of TSC2 in the nucleus of mammalian cells suggests a potential nuclear-specific role for the protein. Nuclear localization of TSC2 has been observed in human cell lines such as HEK293 and HeLa, as well as in rodent cell lines like NIH3T3 and Rat-1(12). Transcription regulation is such a non-canonical role of TSC2 in the nucleus. The presence of two transcription activation domains (TAD1 and TAD2), suggests its possible role in the transcriptional regulation inside the nucleus (13). Moreover, TSC2 have shown to modulate the transcription mediated by the nuclear receptors, where it shows to promote the transcription mediated by the Vitamin D receptor (VDR) and Peroxisome Proliferator-Activated Receptors (PPARs) while it showed to decrease the transcription mediated by the Glucocorticoid and ER alpha receptors (14). The nuclear-cytoplasmic shuttling of TSC2 has been linked with the action of upstream acting kinase AKT/PKB. The phosphorylation mediated by the AKT at Ser939 (S939) and Thr1462 (T1462) of TSC2, have shown to increase cytosolic TSC2 pool while decreasing the TSC2 nuclear translocation (15). TSC2 binding to the promoter of an oncogene *EREG* and its subsequent transcriptional suppression highlighted the role of TSC2 as a transcription factor (16). Although these insights into non-canonical transcriptional functions of TSC2 are emerging, its contribution to the regulation of non-coding RNA genes such as miRNA genes remains largely unexplored. MicroRNAs (miRNAs) are a class of important non-coding RNAs that regulate gene expression by repressing target mRNAs and are increasingly being recognized as key regulators of many cellular functions such as proliferation, differentiation, apoptosis and tumorigenesis (17).

In order to identify miRNA genes regulated by TSC2 as a transcription factor, our laboratory has performed knockdown of TSC2 in cells from an OSCC cell line SCC131, using a pool of four TSC2 targeting siRNAs (18). For the control, SCC131 cells were also transfected separately with a pool of non-targeting Mock siRNAs. Further, the RNA samples from the control and TSC2 knockdown SCC131 cells enriched with small transcripts were subjected to the miRNA microarray analysis, using the SurePrint G3 8X60K chip (Agilent) with 2,549 mature miRNAs probes. The miRNA microarray analysis showed a total of 43 microRNAs to be differentially regulated upon TSC2 knockdown in SCC131 cells (18). Of these, 19 miRNAs showed significant upregulation, while 24 miRNAs were significantly downregulated in cells transfected with TSC2 siRNAs as compared to those transfected with Mock siRNAs (18). Among these, miR-6880-5p emerged as the topmost upregulated miRNA (18). We therefore decided to investigate the transcriptional regulation of miR-6880-5p by TSC2 and further study its role in OSCC (oral squamous cell carcinoma) pathogenesis.

## Results

### Validation of miR-6880-5p upregulation upon TSC2 knockdown in SCC131 cells

To validate the upregulation of miR-6880-5p observed in the miRNA microarray data, the qRT-PCR analysis was performed to quantify its transcript level, using specific primers for miR-6880-5p in TSC2 siRNAs and the Mock siRNAs transfected SCC131 cells. The level of miR-6880-5p was found to be significantly higher in TSC2 siRNAs transfected cells as compared to the Mock siRNAs transfected cells (Figure 1A), validating the miRNA microarray data. The semiquantitative RT-PCR analysis also showed that the level of miR-6880-5p was upregulated in SCC131 cells transfected with TSC2 siRNAs compared to those transfected with the Mock siRNAs (Figure 1B).

**Figure 1:**
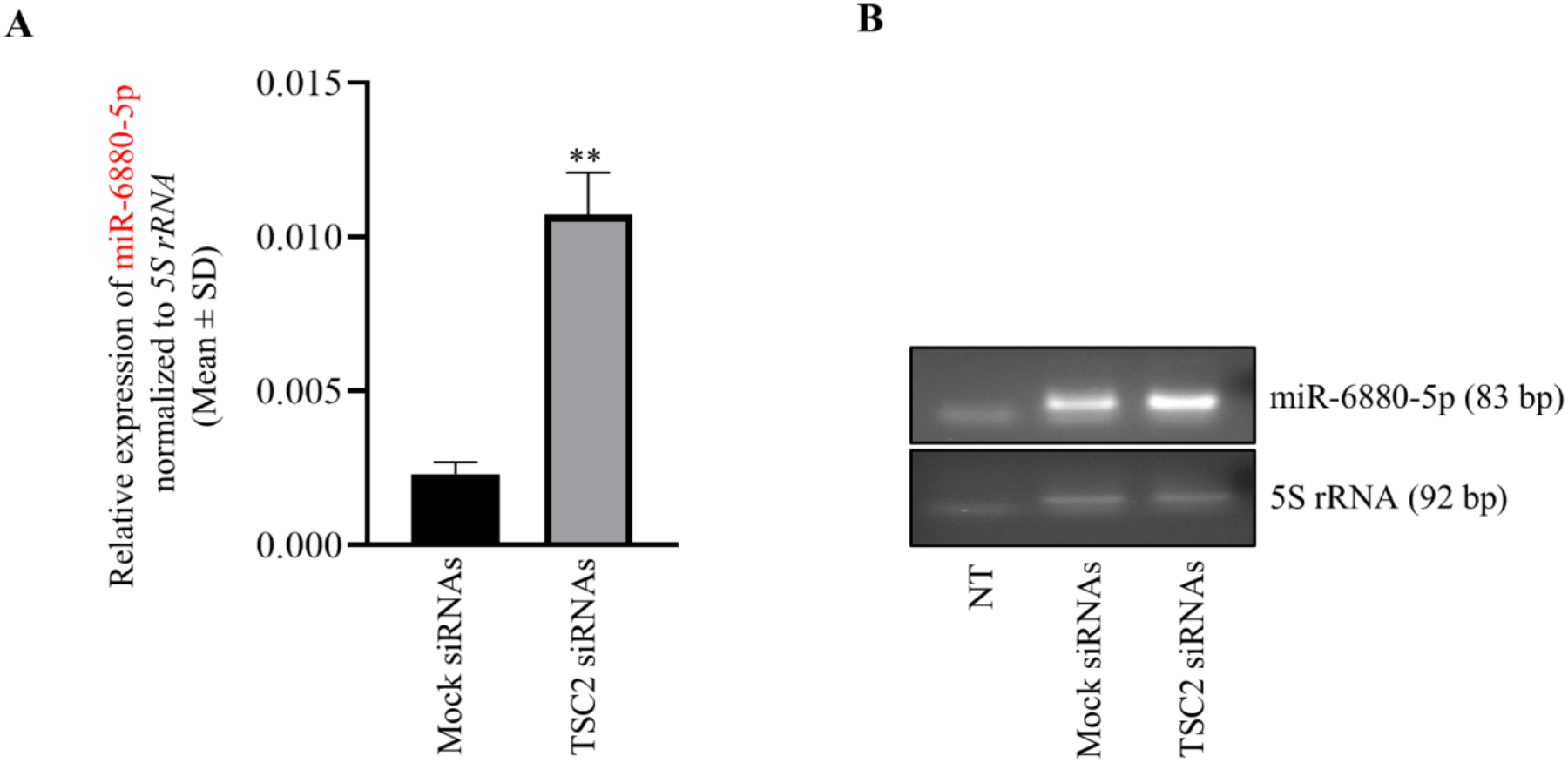
TSC2 negatively regulates the level of miR-6880-5p in SCC131 cells. (A) The qRT-PCR analysis shows a significant increase in the level of miR-6880-5p in cells transfected with TSC2 siRNAs compared to those transfected with the Mock siRNAs. (B) The semiquantitative RT-PCR analysis shows an upregulation of miR-6880-5p in cells transfected with TSC2 siRNAs compared to those transfected with the Mock siRNAs. Each bar is an average of 3 technical replicates. *Abbreviation*: NT, No-template control.

### TSC2 regulates the level of miR-6880-5p in an NLS-dependent manner

To further examine if TSC2 regulates miR-6880-5p at the transcript level, we checked its level in TSC2 overexpressing SCC131 cells using qRT-PCR. As expected, the expression of miR-6880-5p was significantly downregulated in cells transfected with the pTSC2 construct harboring a full-length ORF of *TSC2* compared with those transfected with the vector, pcDNA3.1(+) (Figure 2A and 2B). We then determined if TSC2 regulates the level of miR-6880-5p in an NLS-dependent manner. Fo this, we transfected the SCC131 cells with the vector, pTSC2 and pTSC2-NLSdel (*TSC2* ORF with deleted NLS sequences) and the qRT-PCR analysis was performed. The results showed that the level of miR-6880-5p was significantly downregulated in SCC131 cells transfected with pTSC2 compared with those transfected with vector only [pcDNA3.1(+)], as expected. However, the level of miR-6880-5p was unchanged in the cells transfected with pTSC2-NLSdel compared with those transfected with the vector only (Figure 2B), suggesting that TSC2 negatively regulates the level of miR-6880-5p in an NLS-dependent manner. We also used the Western blot analysis to confirm the nuclear and cytoplasmic distribution of TSC2 in SCC131 cells transfected with pTSC2 and pTSC2-NLSdel (Figure 2C). The results showed that the transfection of SCC131 cells with pTSC2 resulted in an increased level of TSC2 in both cytoplasmic and nuclear fractions, whereas the transfection of SCC131 cells with pTSC2-NLSdel did not increase the nuclear level of TSC2 (Figure 2C), confirming impaired nuclear translocation of TSC2 without an NLS sequence. As expected, the cytoplasmic level of TSC2 remained unaffected by the NLS deletion (Figure 2C).

**Figure 2:**
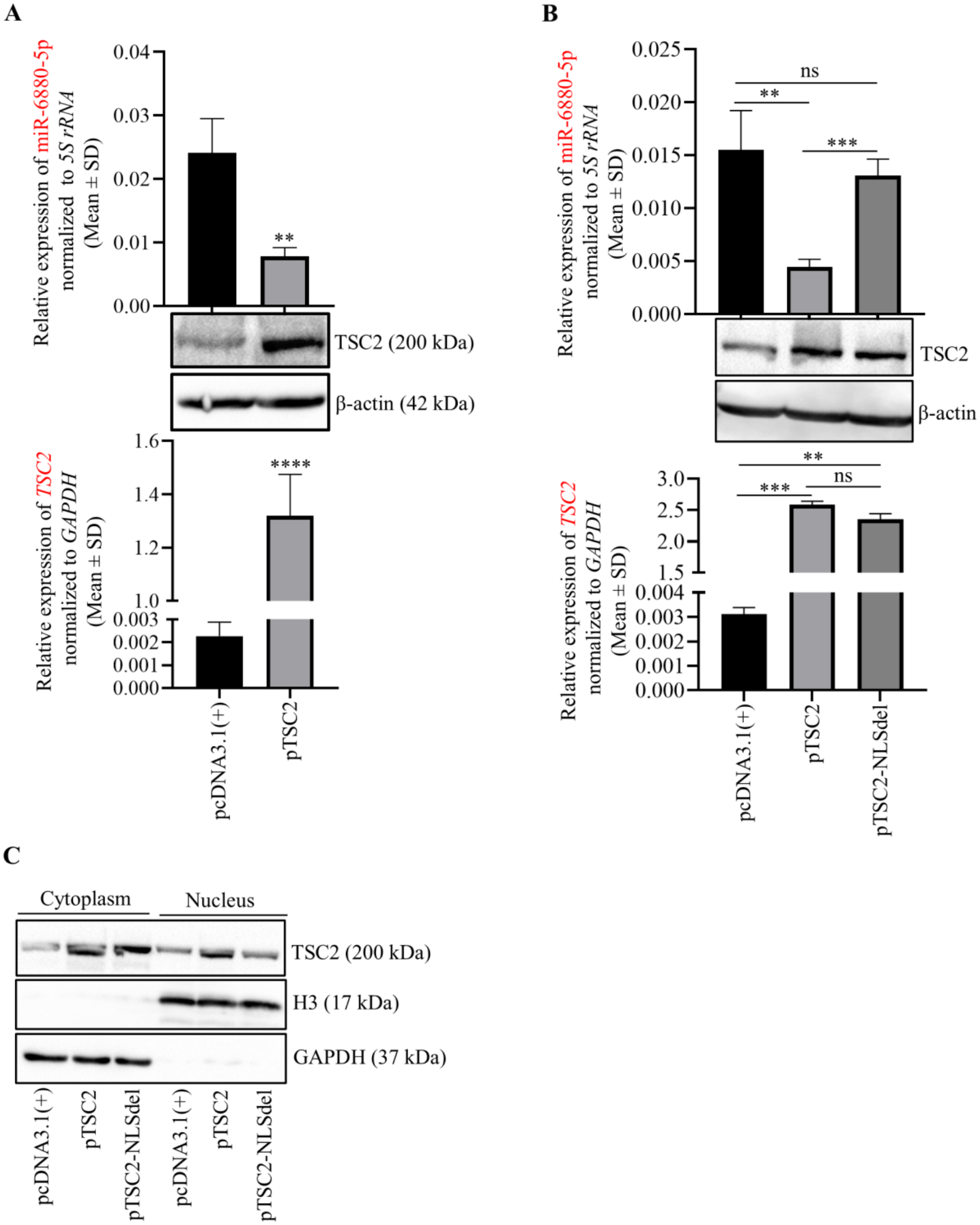
TSC2 reduces miR-6880-5p levels in a nuclear localization signal (NLS)-dependent manner in SCC131 cells. (A) The quantitative RT-PCR (qRT-PCR) analysis to assess the effect of TSC2 overexpression on miR-6880-5p levels in SCC131 cells. Note, transfection of cells with a full-length TSC2 ORF (pTSC2) significantly downregulates the level of miR-6880-5p compared to those transfected with the vector. Each bar is an average of 3 technical replicates. (B) The loss of TSC2-mediated repressive effect on the level of miR-6880-5p in cells transfected with the pTSC2 construct lacking the nuclear localization signal (pTSC2-NLSdel) compared to those transfected with pTSC2, indicating the necessity of nuclear localization for TSC2-mediated regulation of miR-6880-5p. Each bar is an average of 3 technical replicates. (C) The Western blot analysis confirms the nuclear and cytoplasmic distribution of TSC2 upon transfection of SCC131 cells with pcDNA3.1(+), pTSC2 and pTSC2-NLSdel constructs. GAPDH and Histone H3 were used as markers for cytoplasmic and nuclear fractions, respectively.

### Putative promoter sequence of the *MIR6880* gene lacks any promoter activity

As we observed that TSC2 regulates the level of miR-6880-5p in an NLS-dependent manner, we proposed that TSC2 might be transcriptionally regulating the level of miR-6880-5p by binding directly to its gene *MIR6880* promoter. Since the promoter of the *MIR6880* gene has not been characterized so far, we therefore used the promoter prediction tool DBTSS (http://dbtss.hgc.jp/) to retrieve a putative promoter sequence of 499 bp from -255 bp to +244 bp with respect to TSS, and cloned it in the pGL3-Basic vector to generate the p-Pr-MIR6880-F1 construct (Supplementary Figure S1A and S1B), which was then transfected in SCC131 cells along with the relevant controls (e.g., pGL3-Basic and pGL3-Control) followed by the dual-luciferase reporter (DLR) assay (Supplementary Figure S1C). The results showed no significant difference in the luciferase activity between cells transfected with p-Pr-MIR6880-F1 and pGL3-Basic, suggesting that this sequence does not represent the *MIR6880* gene promoter (Supplementary Figure S1C). We then wanted to check if any extended upstream regulatory sequences have any promoter activity. For this, we cloned a larger sequence of 3,031 bp from -2,771 bp to +260 bp with respect to TSS that encompasses the predicted promoter sequence along with additional upstream sequences to generate the p-Pr-MIR6880-F2 construct (Supplementary Figure S2A and S2B), which was then transfected in SCC131 cells along with the relevant controls (e.g., pGL3-Basic and pGL3-Control), followed by the dual-luciferase reporter assay. The results showed no promoter activity for the larger promoter sequence cloned in p-Pr-MIR6880-F2 as well (Supplementary Figure S3), indicating that these putative *MIR6880* promoter sequences do not represent the *MIR6880* gene promoter.

### Host gene *NCOR2* follows the expression pattern of miR-6880-5p

miR-6880-5p is an intronic microRNA located within the intronic region of its host gene, *NCOR2*, on the negative strand (http://genome.ucsc.edu). Its transcription occurs in the same direction as that of the host gene. Since the direction of transcription for both the host gene *NCOR2* and *MIR6880* is the same, we hypothesized that both *MIR6880* and *NCOR2* genes might be co-regulated by the host gene promoter. To investigate this, we performed a qRT-PCR analysis of *NCOR2* levels in TSC2 knockdown and TSC2 overexpressing SCC131 cells. The transcript level of *NCOR2* showed a significant upregulation in cells transfected with TSC2 siRNAs compared to those transfected with Mock siRNAs (Figure 3A). Further, the level of *NCOR2* transcript was significantly downregulated in SCC131 cells transfected with pTSC2 harboring a full-length ORF of the *TSC2* gene compared to those transfected with vector control [pcDNA3.1(+)] (Figure 3B). Whereas, the transcript level of *NCOR2* was restored significantly in cells transfected with pTSC2-NLSdel harboring the *TSC2* gene ORF with deleted NLS sequences compared to those transfected with pTSC2 (Figure 3B). These observations suggested that the transcript level of *NCOR2* follows the same expression pattern as of miR-6880-5p in TSC2 knockdown and TSC2 overexpressing cells (Figure 3A and 3B). This also suggested that the expression of *NCOR2*, like miR-6880-5p, is being regulated by TSC2 in an NLS-dependent manner. Since the direction of transcription for *MIR6880* and *NCOR2* is the same, it is possible that both genes are co-transcribed by the same host gene promoter.

**Figure 3:**
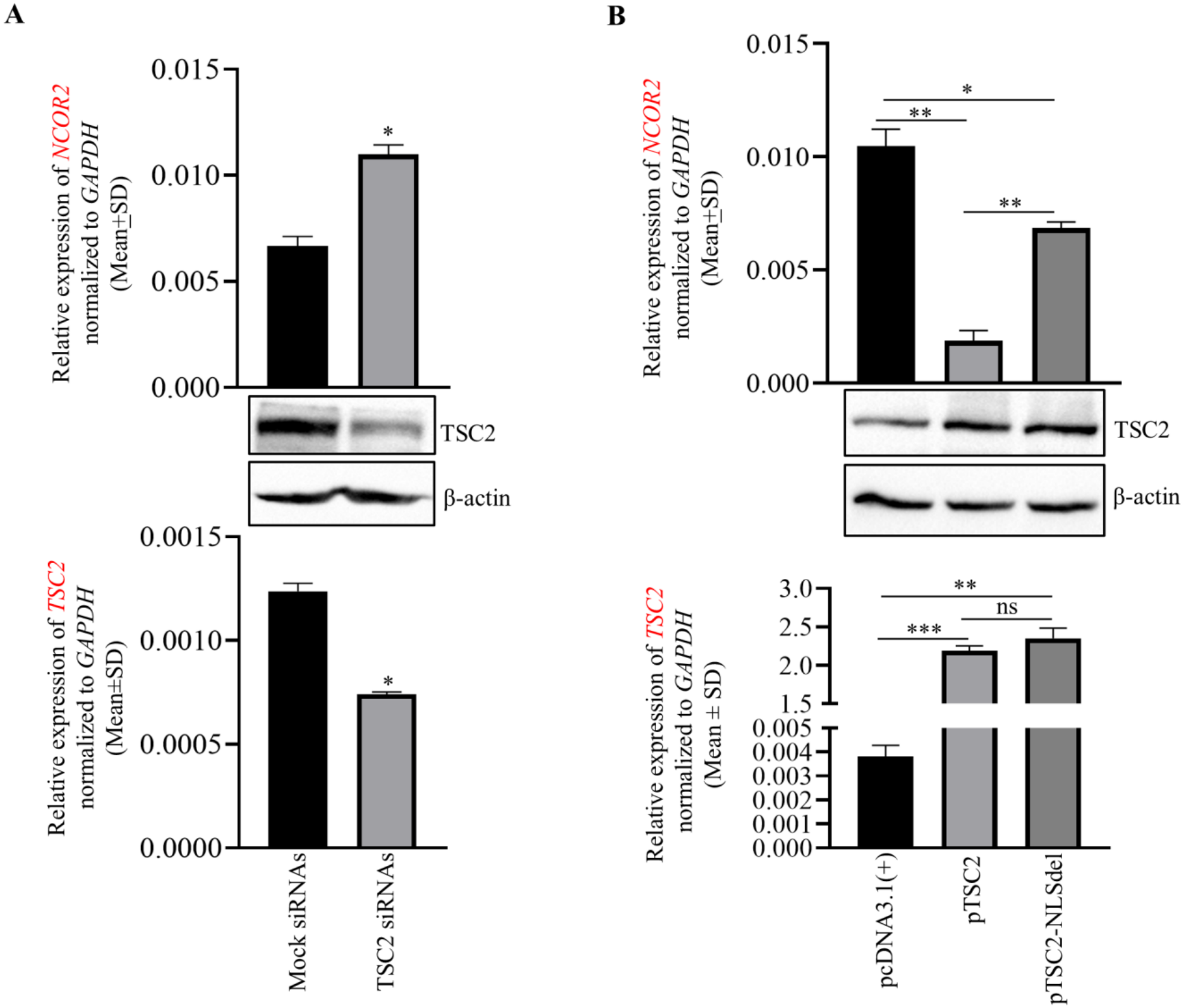
TSC2 regulates the levels of *NCOR2* in an NLS-dependent manner in SCC131 cells. (A) The *NCOR2* transcript level was found to be significantly increased in cells transfected with TSC2 siRNAs as compared to Mock siRNAs transfected cells. (B) The *NCOR2* transcript level was significantly reduced in cells transfected with pTSC2 compared to those transfected with the vector [pcDNA3.1(+)]. Note, the level of *NCOR2* was rescued in cells transfected with pTSC2-NLSdel compared to those transfected with pTSC2. Each bar is an average of 3 technical replicates.

### Identification and characterization of host gene *NCOR2* promoter

Since the promoter of the host gene *NCOR2* is not known, we first wanted to identify and characterize it. To this end, we retrieved a putative *NCOR2* gene promoter sequence of 602 bp ( -333 bp to +269 bp with respect to TSS) from the DBTSS database (http://dbtss.hgc.jp) and cloned it in the pGL3-Basic vector to generate the p-Pr-NCOR2 construct (Supplementary Figure S4A and S4B), which was then transfected in SCC131 cells along with the relevant controls (e.g., pGL3-Basic and pGL3-Control), followed by the dual-luciferase reporter (DLR) assay. The results showed a significant increase in the luciferase activity in cells transfected with p-Pr-NCOR2 as compared to those transfected with pGL3-Basic (Supplementary Figure S5), suggesting that the putative promoter sequence represents the *NCOR2* gene promoter.

### TSC2 represses the *NCOR2* promoter activity in an NLS and dose-dependent manner

To examine if TSC2 regulates the levels of miR-6880-5p and *NCOR2* transcriptionally, we co-transfected SCC131 cells with the *NCOR2* promoter construct p-Pr-NCOR2 with either the wild-type *TSC2* ORF construct pTSC2 or the vector control pcDNA3.1(+) separately and performed a dual-luciferase reporter (DLR) assay. The results showed that the cells co-transfected with p-Pr-NCOR2 and pTSC2 showed a significantly reduced luciferase activity compared to those co-transfected with the p-Pr-NCOR2 and the vector control (Supplementary Figure S6), suggesting that TSC2 negatively regulates the *NCOR2* promoter activity. To determine if TSC2 regulated the *NCOR2* promoter activity in a dose- and NLS-dependent manner, we co-transfected SCC131 cells with p-Pr-NCOR2 and pTSC2-NLSdel, the vector or an increasing quantity of pTSC2, and performed the dual-luciferase reporter assay (Figure 4). A significant decrease in the luciferase activity was observed in cells co-transfected with p-Pr-NCOR2 and pTSC2 in a dose-dependent manner compared with those co-transfected with p-Pr-NCOR2 and pcDNA3.1(+) (Figure 4), suggesting that TSC2 repressing the *NCOR2* promoter activity in a dose-dependent manner. Further, no significant difference in the luciferase activity was observed between cells co-transfected with p-Pr-NCOR2 and pTSC2-NLSdel compared to those co-transfected with p-Pr-NCOR2 and pcDNA3.1(+) (Figure 4). Further, the luciferase activity was rescued in cells co-transfected with p-Pr-NCOR2 and pTSC2-NLSdel (600 ng) compared to those co-transfected with p-Pr-NCOR2 and pTSC2 (600 ng) (Figure 4). These observations suggested that TSC2 represses the *NCOR2* gene promoter activity in an NLS-dependent manner.

**Figure 4:**
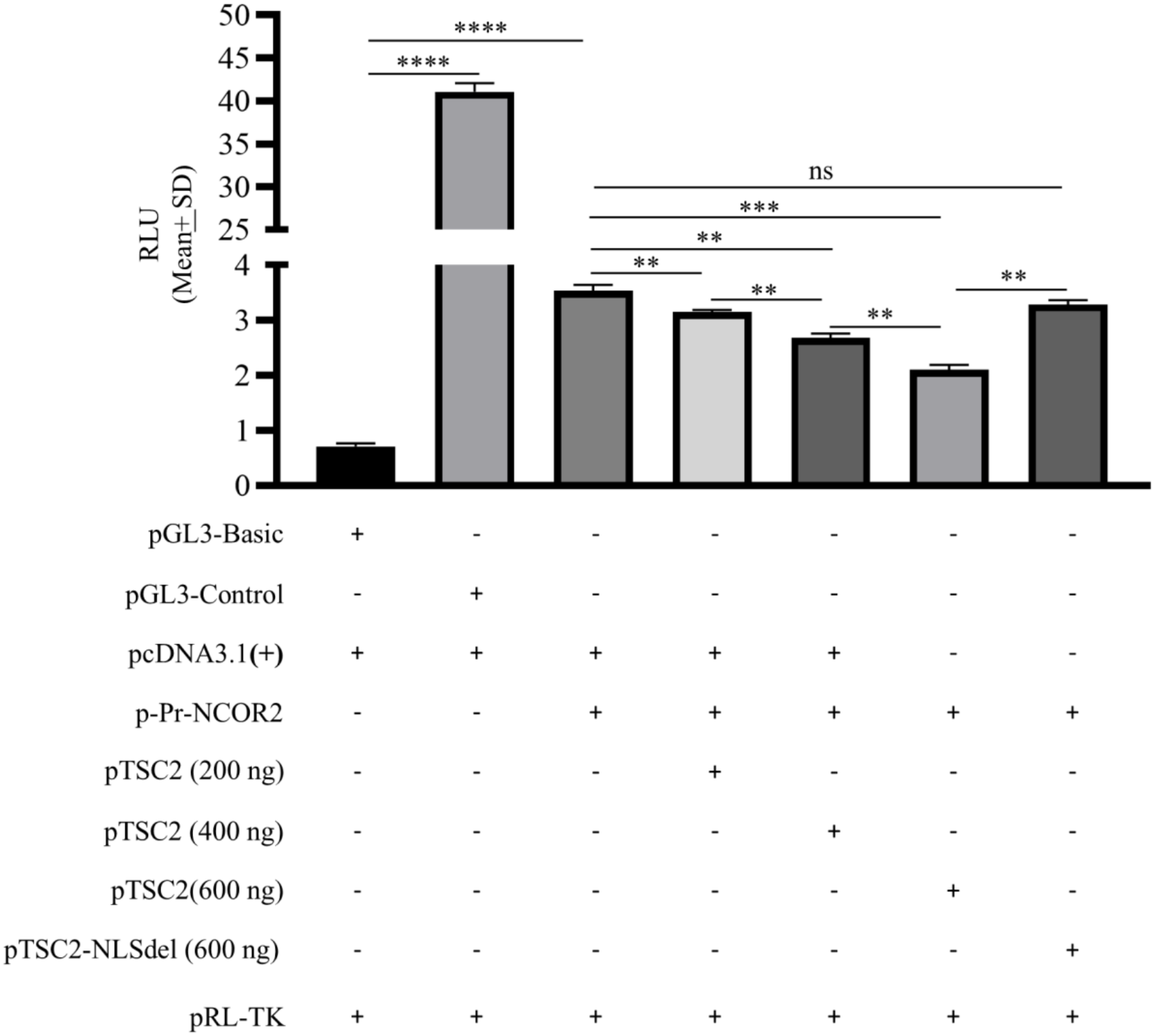
TSC2 overexpression supresses the *NCOR2* gene promoter activity in an NLS-dependent manner in SCC131 cells. For the dual-luciferase reporter assay to assess the effect of TSC2 overexpression on the *NCOR2* gene promoter activity, SCC131 cells were co-transfected with a luciferase reporter construct containing the *NCOR2* promoter (p-Pr-NCOR2) and either pTSC2, pTSC2-NLSdel or vector control. Cells with p-Pr-NCOR2 and an increasing quantity of a full-length TSC2 (pTSC2) exhibited significant reduction in the luciferase activity compared to those with the vector control and p-Pr-NCOR2. Note, the increasing dosage of pTSC2 (200 ng, 400 ng and 600 ng) showed a concomitant decrease in the *NCOR2* gene promoter activity. Also note, co-transfection of cells with p-Pr-NCOR2 and pTSC2-NLSdel abrogated this suppressive effect as the RLU was significantly increased in cells co-transfected with p-Pr-NCOR2 and pTSC2-NLSdel (600 ng) compared to those co-transfected with p-Pr-NCOR2 and pTSC2 (600 ng). Each bar is an average of 3 biological replicates. *Abbreviation*: RLU, Relative light unit.

### TSC2 binds directly to the *NCOR2* gene promoter to co-regulate *MIR6880* and *NCOR2* expression

To determine if TSC2 binds directly to the host *NCOR2* gene promoter to regulate it and miR-6880-5p transcriptionally, we scanned the *NCOR2* gene promoter manually to find the putative TSC2 binding regions (5’GCCTTG3’), and found four such consensus regions NCOR2R1, NCOR2R2, NCOR2R3 and NCOR2R4 (Figure 5A). We then used the chromatin immunoprecipitation (ChIP) assay and the qRT-PCR analysis to quantify the enrichment of putative TSC2 binding regions in the *NCOR2* gene promoter (Figure 5B). To assess the specificity and relative enrichment of these putative TSC2 binding regions, we compared the qRT-PCR results obtained from the anti-TSC2 immunoprecipitated samples to those from a non-specific IgG control (an IgG antibody immunoprecipitated sample) (Figure 5B). The fold enrichment was calculated by normalizing the signal from the TSC2 antibody to the IgG control, allowing us to determine the extent of TSC2 binding at the different *NCOR2* promoter regions. The known TSC2 binding region in the *EREG* promoter was used as a positive control (Figure 5B). The results showed that among the four putative TSC2 binding regions, NCOR2R3 and NCOR2R4 showed approximately four-fold enrichment in the anti-TSC2 immunoprecipitated samples compared to the IgG control (Figure 5B), suggesting that TSC2 binds directly to NCOR2R3 and NCOR2R4 of the *NCOR2* gene promoter, and transcriptionally regulates the expression of both *NCOR2* and miR-6880-5p. As expected, the qRT-PCR analysis showed more than 4-fold enrichment of the *EREG* promoter region in the anti-TSC2 immunoprecipitated sample compared to the IgG control (Figure 5B).

**Figure 5:**
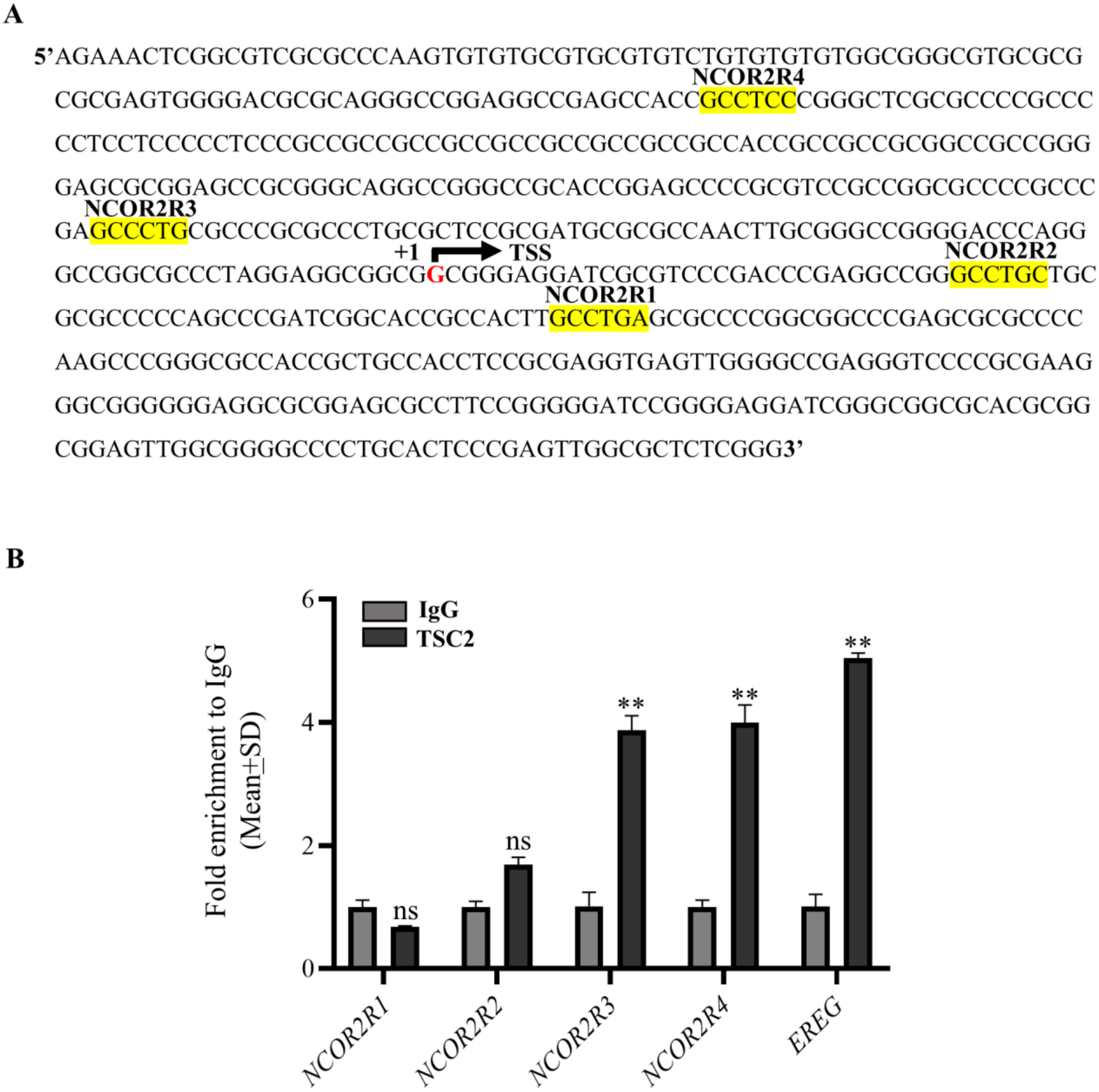
The ChIP analysis to determine the binding of TSC2 to the *NCOR2* promoter. (A) The *NCOR2* promoter sequence indicating the locations of four putative TSC2 binding regions: NCOR2R1, NCOR2R2, NCOR2R3 and NCOR2R4. (B) Quantitative RT-PCR results from the ChIP analysis showing the fold enrichment of four TSC2 binding regions relative to a rabbit IgG control. Note, TSC2 binds specifically to NCOR2R3 and NCOR2R4 in the *NCOR2* promoter. As expected, TSC2 also binds to the promoter region of the *EREG* gene, which served as a positive control. Each bar is an average of 3 technical replicates.

### *In silico* identification of putative gene target(s) of miR-6880-5p

MicroRNAs are known to exert its downstream effects through regulating the expression of target gene(s). To identify the potential gene target(s) of miR-6880-5p, we employed following four widely used computational miRNA target prediction tools: TargetScan Human8.0, miRDB, microT-CDS and miRWalk (Supplementary Table S1). Initially, we selected those genes which were predicted by at least 3 out of the 4 target prediction tools. This led to the identification of following four miR-6880-5p targets: *ARF3* (ADP-ribosylation factor 3), *HPCAL1* (Hippocalcin-like 1), *GAS7* (Growth Arrest Specific 7), and *HOXA9* (Homeobox A9) (Supplementary Table S1).

### Identification of *ARF3* as a gene target for miR-6880-5p

To determine whether miR-6880-5p regulates the transcript levels of its predicted target genes, we first cloned the pre-miR-6880 sequence in the pcDNA3-EGFP vector and the construct was named as pmiR-6880. Since both miR-6880-5p and miR-6880-3p can potentially be processed from the same precursor pre-miR6880, we transfected SCC131 cells with pmiR-6880 and pcDNA-EGFP separately and used the qRT-PCR analysis to assess their levels (Supplementary Figure S7A). The results showed a significant increase in the level of miR-6880-5p in cells transfected with pmiR-6880 compared to those transfected with the vector (Supplementary Figure S7A), indicating efficient processing and expression of miR-6880-5p. In contrast, the level of miR-6880-3p did not show any significant change in cells transfected with pmiR-6880 compared to those transfected with the vector (Supplementary Figure S7A), suggesting preferential selection of 5p strand (miR-6880-5p) or reduced stability of the 3p strand (miR-6880-3p) in SCC131 cells.

We then transfected SCC131 cells with pmiR-6880 and pcDNA3-EGFP separately and assessed the transcript levels of four potential target genes by qRT-PCR (Supplementary Figure S7B). The qRT-PCR analysis revealed a significant downregulation of the transcript level of *ARF3* in pmiR-6880 transfected cells compared to those transfected with the vector, whereas the expression levels of *HPCAL1*, *GAS7*, and *HOXA9* remained unchanged in pmiR-6880 transfected cells compared to those transfected with the vector (Supplementary Figure S7B). These findings suggested that miR-6880-5p regulates the transcript level of *ARF3*. To see if miR-6880-5p regulates the protein level of ARF3 too, we transfected SCC131 cells with pmiR-6880 and pcDNA3-EGFP separately and used the Western blot analysis. The results showed a marked decrease in the protein level of ARF3 in cells transfected with pmiR-6880 compared to those transfected with pcDNA3-EGFP (Figure 6A), suggesting that miR-6880-5p regulates ARF3 at the protein level as well. To determine if miR-6880-5p regulates the levels of ARF3 in a dose-dependent manner, we transfected SCC131 cells with an increasing quantity of pmiR-6880 and the vector (Figure 6B), followed by Western blot and qRT-PCR analyses. The results showed a concomitant decrease in both transcript and protein levels of ARF3 with increasing levels of pmiR-6880 (Figure 6B), suggesting that miR-6880-5p negatively regulates both the transcript and protein levels of ARF3 in a dose-dependent manner.

**Figure 6:**
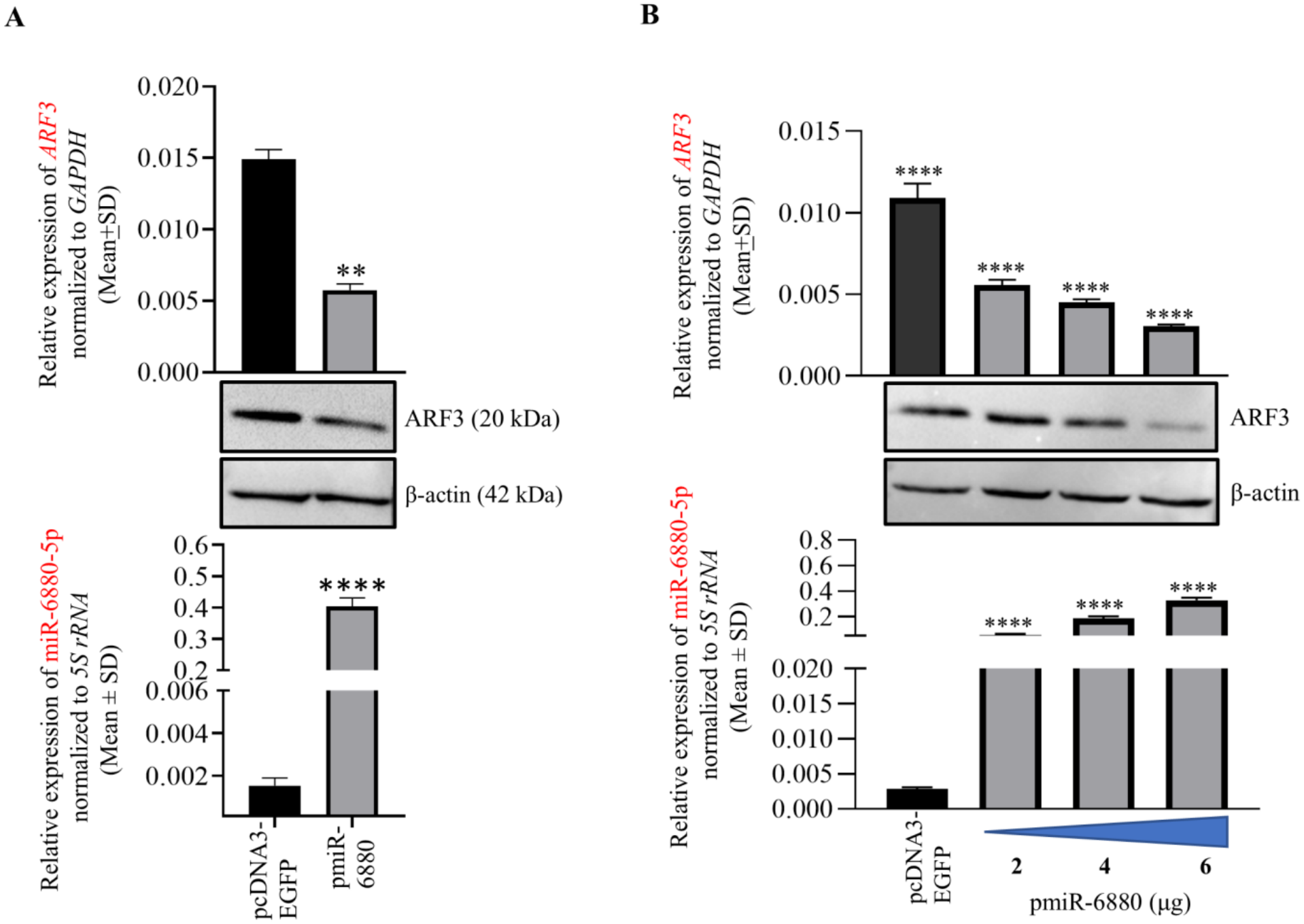
Identification of *ARF3* as a target gene for miR-6880-5p in SCC131 cells. (A) Transient transfection of pmiR-6880 in cells causes reduced levels of both ARF3 transcript and protein as compared to those transfected with the vector. (B) Dose-dependent regulation of ARF3 by miR-6880-5p. Note, increasing levels of pmiR-6880 cause a concomitant decrease in the levels of both ARF3 transcript and protein. Each bar is an average of 3 technical replicates.

### Confirmation of a direct interaction between miR-6880-5p and the 3’UTR of *ARF3* by the dual-luciferase reporter assay

MicroRNAs typically regulate gene expression by binding to the 3’ untranslated regions (3’UTRs) of their target genes. To determine whether miR-6880-5p follows this mechanism, we first investigated the presence of potential miR-6880-5p target sites (TSs) in the 3’UTR of the *ARF3* gene. The bioinformatics analysis identified a putative TS in the 3’UTR of *ARF3*, which appears to be evolutionarily conserved across species (Supplementary Figure S8A). We then cloned the 3’UTR of *ARF3* in the pMIR-REPORT vector to generate p3’UTR-S (Supplementary Figure S8B). Additionally, we generated a mutant version, p3’UTR-M (Supplementary Figure S8B), in which the predicted miR-6880-5p TS was abrogated using site-directed mutagenesis (Supplementary Figure S8B). To assess the direct interaction between miR-6880-5p and 3’UTR of *ARF3*, SCC131 cells were co-transfected with p3’UTR-S + pmiR-6880, p3’UTR-S + the vector or p3’UTR-M + pmiR-6880, and the luciferase activity was determined. A significant reduction in the luciferase signal was observed in cells co-transfected with p3’UTR-S and pmiR-6880 compared to those co-transfected with p3’UTR-S and the vector (Supplementary Figure S8C), suggesting that miR-6880-5p directly targets the 3’UTR of *ARF3*. Further, no significant change in the luciferase activity was detected in cells transfected p3’UTR-M and pmiR-6880 compared to those co-transfected with p3’UTR-S and the vector (Supplementary Figure S8C). The luciferase activity was significantly increased in cells co-transfected with p3’UTR-M + pmiR6880 compared to those transfected with p3’UTR-S + pmiR-6880, due to the absence of a functional TS in p3’UTR-M (Supplementary Figure S8C). These observations suggested that miR-6880-5p binds to the *ARF3* 3’UTR in a sequence-specific manner.

### TSC2 regulates the levels of ARF3 via miR-6880-5p in SCC131 cells

Since TSC2 negatively regulates the levels of miR-6880-5p, which in turn suppresses the levels of ARF3, it is reasonable to assume that TSC2 positively regulates the levels of ARF3. To examine this regulatory axis, we checked both the transcript and protein levels of ARF3, using qRT-PCR and Western blot analyses, in TSC2 knockdown and TSC2 overexpressing SCC131 cells. The results showed decreased levels of both ARF3 transcript and protein with an increased level of miR-6880-5p in cells transfected with TSC2 siRNAs compared to those transfected with Mock siRNAs (Figure 7A). In contrast, cells transfected with pTSC2 showed increased levels of ARF3 transcript and protein with a decreased level of miR-6880-5p compared to those transfected with the vector (Figure 7B). However, the cells transfected with pTSC2-NLSdel did not show any appreciable change in the levels of ARF3 transcript and protein and miR-6880-5p compared to those transfected with the vector (Figure 7B). These findings collectively suggested that TSC2 positively regulates the levels of ARF3 in an NLS-dependent manner, through modulation of the levels of miR-6880-5p.

**Figure 7:**
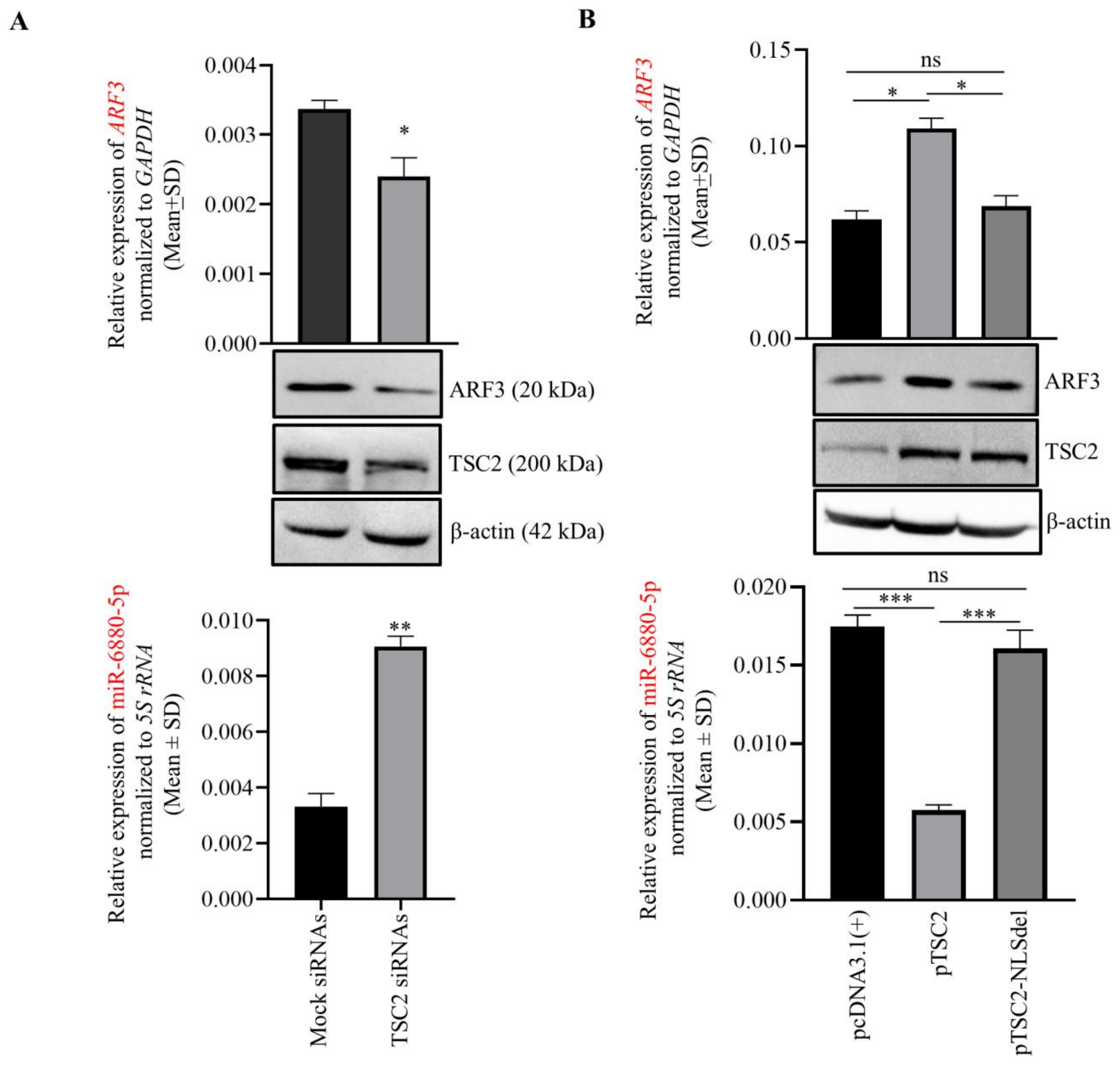
TSC2 regulates the levels of ARF3 via miR-6880-5p in an NLS-dependent manner in SCC131 cells. (A) The qRT-PCR and Western blot analyses of ARF3 in cells following TSC2 knockdown. The levels of both ARF3 transcript and protein decreases when the miR-6880-5p level is upregulated in cells transfected with TSC2 siRNAs compared to those transfected with Mock siRNAs, suggesting that TSC2 regulates ARF3 via miR-6880-5p. (B) Transfection of pTSC2 in cells leads to decreased levels of miR-6880-5p and a corresponding upregulation of ARF3 at both transcript and protein levels compared to those transfected with the vector. However, this effect is lost in cells transfected with pTSC2-NLSdel, where the level of miR-6880-5p does not decrease compared to the vector transfected cells, indicating that the nuclear localization of TSC2 is required for miR-6880-5p mediated regulation of ARF3. Each bar is an average of 3 technical replicates.

### Role of TSC2, miR-6880-5p, and ARF3 on OSCC cell proliferation

To assess the functional involvement of the TSC2/miR-6880-5p/ARF3 axis in regulating cell proliferation, we transiently transfected cells from OSCC cell lines SCC131 and SCC084 with plasmid constructs encoding TSC2 (pTSC2), miR-6880-5p (pmiR-6880), ARF3 (pARF3) and the vector separately. Following transfection, we assessed the rate of cell proliferation using two complementary assays: the trypan blue dye exclusion assay, which evaluates cell viability and proliferation, and the BrdU (bromodeoxyuridine) incorporation assay, which measures DNA synthesis during cell division. As expected, cells transfected with pTSC2 showed a significant reduction in the proliferation rate of both SCC131 and SCC084 cells compared to those transfected with vector [pcDNA3.1(+)] (Supplementary Figures S9 and S10), supporting its role as an anti-proliferative biomolecule. In contrast, cells transfected with pmiR-6880 showed a significant increase in cell proliferation compared to those transfected with vector (pcDNA3-EGFP) (Supplementary Figures S9 and S10), suggesting that miR-6880-5p acts as a pro-proliferative agent. Interestingly, cells transfected with pARF3 also showed a significant decrease in proliferation compared to those transfected with vector [pcDNA3.1(+)] (Supplementary Figures S9 and S10), suggesting that ARF3 functions as another anti-proliferative biomolecule in the axis. These findings collectively indicate that TSC2 inhibit OSCC progression by downregulating miR-6880-5p, thereby relieving its suppression of ARF3.

### ARF3 expression depends on the presence or absence of its 3’UTR

Since miR-6880-5p regulates the levels of *ARF3* through binding to its 3’UTR, we now wanted to determine if the protein levels of ARF3 depend on the presence or the absence of its 3’UTR. To this end, we cloned a complete ORF of *ARF3* in pcDNA3.1(+) and designated the construct as pARF3 (Supplementary Figure S11A). We also generated two more constructs: pARF3-3’UTR-S by linking the wild-type 3’UTR of *ARF3* downstream to its complete ORF with a functional TS (Supplementary Figure S11A), and pARF3-3’UTR-M horboring the 3’UTR of *ARF3* with abrogated TS downstream to the complete *ARF3* ORF (Supplementary Figure S11A). We then transfected pcDNA3.1(+) alone or co-transfected the vector, pARF3, pARF3-3’UTR-S and pARF3-3’UTR-M with pmiR-6880 in SCC131 and SCC084 cells and determined the levels of the ARF3 protein (Supplementary Figure S11B). The ARF3 level in SCC131 cells co-transfected with pmiR-6880 and pcDNA3.1(+) showed a marked decrease as compared with those transfected with only the vector due to the targeting of endogenous ARF3 by miR-6880-5p (Supplementary Figure S11B). The ARF3 protein level was high in SCC131 cells co-transfected with pmiR-6880 and pARF3 as compared to those co-transfected with pmiR-6880 and pcDNA3.1(+) (Supplementary Figure S11B). The level of ARF3 decreased in SCC131 cells co-transfected with pmiR-6880 and pARF3-3’UTR-S as compared to those co-transfected with pmiR-6880 and pARF3 because of the presence of a functional TS in the 3’UTR in pARF3-3’UTR-S (Supplementary Figure S11B). The ARF3 level was rescued in SCC131 cells co-transfected with pmiR-6880 and pARF3-3’UTR-M compared to those co-transfected with pmiR-6880 and pARF3-3’UTR-S and was comparable to those transfected with pmiR-6880 and pARF3, as the pARF3-3’UTR-M construct is as good as pARF3 because of its mutated TS that cannot be targeted by miR-6880-5p (Supplementary Figure S11B). Similar results were obtained in SCC084 cells (Supplementary Figure S11B). These observations suggested that the levels of the ARF3 protein depends on the presence or absence of 3’UTR of *ARF3*.

### miR-6880-5p enhances cell proliferation, in part, by targeting the 3’UTR of *ARF3*

To explore how miR-6880-5p regulates ARF3 in the context of cell proliferation, SCC131 and SCC084 cells were transfected with the vector only or co-transfected with the vector, pARF3, pARF3-3’UTR-S and pARF3-3’UTR-M with pmiR-6880 in SCC131 and SCC084 cells, and the rate of cell proliferation was then assessed using the trypan blue dye exclusion (Supplementary Figure S12A) and BrdU incorporation assays (Supplementary Figure S12B). Using the trypan blue dye exclusion assay, we observed increased proliferation of cells co-transfected with pmiR-6880 and the vector as compared with those transfected with the vector (Supplementary Figure S12A). However, when cells were co-transfected with pmiR-6880 and pARF3, a reduction in cell proliferation was observed relative to those co-transfected with pmiR-6880 and the vector (Supplementary Figure S12A). Interestingly, co-transfection of SCC131 and SCC084 cells with pmiR-6880 and pARF3-3’UTR-S led to increased proliferation compared to those co-transfected with pARF3 and pmiR-6880, which can be attributed to the presence of a functional miR-6880-5p TS in the 3’UTR of *ARF3* (Supplementary Figure S12A). In contrast, cells co-transfected with pmiR-6880 and pARF3-3’UTR-M, which lacks a functional TS, did not exhibit any significant change in proliferation compared to those co-transfected with pmiR-6880 and pARF3, because of the mutated TS that cannot be targeted by miR-6880-5p (Supplementary Figure S12A). The BrdU incorporation assay showed similar findings for SCC131 and SCC084 cells (Supplementary Figure S12B). These findings suggested that miR-6880-5p enhances cell proliferation at least, in part, by targeting the 3’UTR of *ARF3*.

### miR-6880-5p enhances anchorage-independent growth, in part, by targeting the 3’UTR of *ARF3*

To assess the effect of miR-6880-5p mediated regulation of *ARF3* on anchorage-independent growth of SCC131 and SCC084 cells, we transfected the cells with the vector alone, co-transfected the vector with pmiR-6880 or different *ARF3* overexpression constructs (viz., pARF3, pARF3-3’UTR-S and pARF3-3’UTR-M) with pmiR-6880 and performed the soft agar colony forming assay to determine the colony forming capabilities of transfected cells. The results showed a significant increase in the number of colonies in SCC131 cells co-transfected with pmiR-6880 and the pcDNA3.1(+) as compared to those transfected with the vector only (Supplementary Figure S13A). SCC131 cells co-transfected with pmiR-6880 and pARF3-3’UTR-S showed a significant increase in the number of colonies compared with those co-transfected with pmiR-6880 and pARF3 (Supplementary Figure S13A). SCC131 cells co-transfected with pmiR-6880 and pARF3-3’UTR-M showed a significant decrease in number of colonies compared to those co-transfected with pmiR-6880 and pARF3-3’UTR-S (Supplementary Figure S13A). Further, SCC131 cells co-transfected with pmiR-6880 and pARF3-3’UTR-M showed no significant decrease in colony numbers compared to those co-transfected with pmiR-6880 and pARF3 (Supplementary Figures S13A). Similar observations were made for SCC084 cells as well (Supplementary Figure S13B). The above observations suggested that miR-6880-5p promotes anchorage-independent growth, in part, by targeting the 3’UTR of *ARF3*.

### miR-6880-5p reduces cellular apoptosis, in part, by targeting the 3’UTR of *ARF3*

To investigate if miR-6880-5p mediates the increase in the rate of cell proliferation by reducing the apoptosis of OSCC cells, we performed the caspase-3 activation assay to analyse the apoptosis in both SCC131 and SCC084 cells. To this end, we used *ARF3* overexpression constructs pARF3, pARF3-3’UTR-S, pARF3-3’UTR-M, along with pmiR-6880 and the vector. The co-transfection of SCC131 cells with pmiR-6880 and the vector showed a decrease in apoptosis as compared to those transfected with the vector only (Supplementary Figure S14A). As expected, SCC131 cells co-transfected with pmiR-6880 and pARF3 showed increased apoptosis compared to those co-transfected with pmiR-6880 and the vector (Supplementary Figure S14A). Cells co-transfected with pmiR-6880 and pARF3-3’UTR-S showed a decrease in the rate of apoptosis compared with those co-transfected with miR-6880 and pARF3 (Supplementary Figure S14A). Cells co-transfected with pmiR-6880 and pARF3-3’UTR-M showed no difference in the rate of apoptosis as compared with those co-transfected with pmiR-6880 and pARF3 due to the lack of a functional TS in the 3’UTR of pARF3-3’UTR-M (Supplementary Figure S14A). Similar observations were made for SCC084 cells (Supplementary Figure S14B). These observations suggested that miR-6880-5p decreases the rate of apoptosis, in part, by targeting the 3’UTR of *ARF3*.

### Overexpression of miR-6880-5p leads to the activation, while overexpression of ARF3 leads to a decrease in the activation of the PI3K-AKT-MTOR pathway

The PI3K-AKT-MTOR signalling pathway is among the most dysregulated molecular cascades in human cancers, contributing to aberrant cell growth, survival, and metabolic regulation (Figure 8A). To explore its regulation by miR-6880-5p and ARF3, we assessed the expression of key components and downstream effectors of the PI3K-AKT-MTOR pathway by the Western blot analysis in SCC131 and SCC084 cells transfected with pmiR-6880 or pARF3 along with relevant controls [e.g., pcDNA3-EGFP and pcDNA3.1(+)] (Figure 8B and 8C). The results showed that the transfection of SCC131 and SCC084 cells with pmiR-6880 resulted in an increased level of p-AKT without affecting the total AKT level compared with those transfected with the vector pcDNA3-EGFP (Figure 8B). In contrast, the SCC131 and SCC084 cells transfected with pARF3 showed a decreased level of p-AKT while the total AKT remained unchanged compared with those transfected with the vector pcDNA3.1(+) (Figure 8C). These observations suggested that the pmiR-6880-5p/ARF3 axis functions upstream to AKT in this pathway. Further, we also determined the phosphorylation status of S6K1 (p-S6K1), a read-out for the PI3K-AKT-MTOR pathway, in pmiR-6880 or pARF3 transfected cells. The SCC131 and SCC084 cells transfected with pmiR-6880 showed an elevated level of p-S6K1 without affecting the total level of S6K1 compared to those transfected with the vector pcDNA3-EGFP (Figure 8B). In contrast, SCC131 and SCC084 cells transfected with pARF3 showed a reduced level of p-S6K1 without altering the level of total S6K1 compared with those transfected with the vector pcDNA3.1(+) (Figure 8C). Moreover, we assessed the impact of miR-6880-5p overexpression on ARF3 expression. As expected, a marked reduction in the level of ARF3 protein was observed upon transfection of SCC131 and SCC084 cells with pmiR-6880 compared to those transfected with the vector (pcDNA3-EGFP) (Figure 8B). Further, transfection of SCC131 and SCC084 cells with pARF3 resulted in an elevated level of ARF3 protein compared to those transfected with the vector (Figure 8C), confirming successful overexpression of ARF3. The above observations suggested that miR-6880-5p increases the PI3K-AKT-MTOR signalling, while ARF3 decreases the PI3K-AKT-MTOR signalling by acting as a negative regulator.

**Figure 8:**
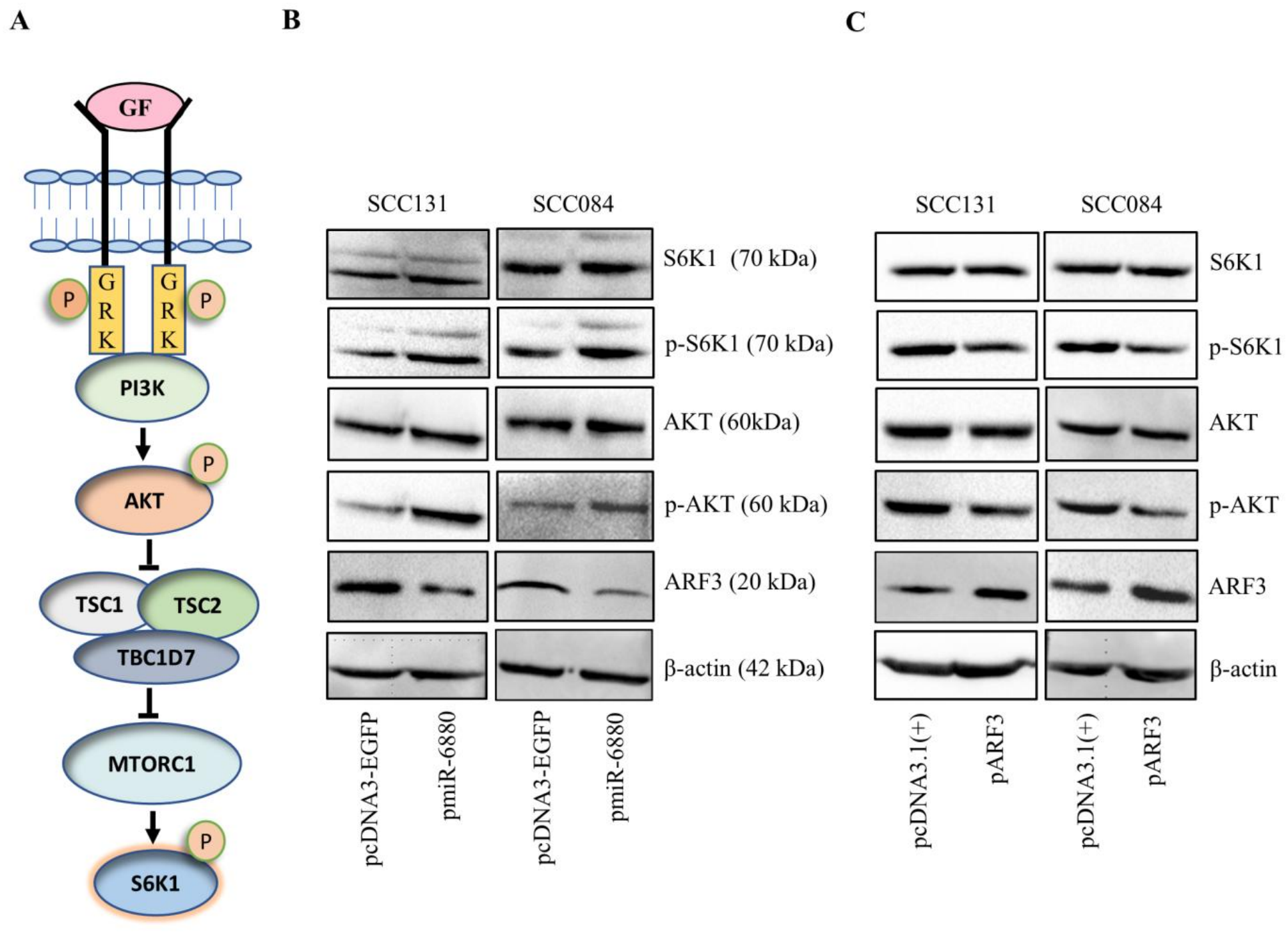
Effects of miR-6880-5p and ARF3 on the PI3K-AKT-MTOR signalling pathway. (A) Schematic representation of the PI3K-AKT-MTOR pathway. (B) The miR-6880-5p overexpression shows increased levels of p-S6K1 and p-AKT in pmiR-6880 transfected cells compared to those transfected with the vector. (C) The ARF3 overexpression shows decreased levels of p-S6K1 and p-AKT in pARF3 transfected cells as compared to those transfected with the vector.

### AKT inhibition increases nuclear localization of TSC2, and causes inhibition of miR-6880-5p expression

Phosphorylation status of AKT has been shown earlier to regulate the subcellular localization of TSC2, particularly to increase its nuclear localization due to the inhibition of AKT (15). Since TSC2 acts as a transcriptional repressor for both *MIR6880* and its host gene *NCOR2*, we hypothesized that the AKT inhibition could influence the expression of miR-6880-5p and its direct gene target ARF3. Therefore, we treated SCC131 and SCC084 cells with the AKT inhibitor AKTi or DMSO as a vehicle control and determined the levels of miR-6880-5p (Figure 9). The results showed a significant decrease in the level of miR-6880-5p in SCC131 and SCC084 cells treated with AKTi compared to those treated with DMSO (Figure 9A and 9B). To confirm the inhibition of AKT in cells by AKTi, we checked the protein levels of both the p-AKT and total AKT in AKTi- and DMSO-treated cells by the Western blot analysis (Figure 9A and 9B). The results confirmed a marked decrease in p-AKT levels in both SCC131 and SCC084 cells treated with AKTi compared to those treated with DMSO (Figure 9A and 9B). Further, SCC131 and SCC084 cells treated with AKTi showed a marked reduction in the levels of p-TSC2 as compared to those treated with DMSO (Figure 9A and 9B). This decrease facilitated the nuclear accumulation of TSC2 in SCC131 and SCC084 cells treated with AKTi compared to those treated with DMSO (Supplementary Figure S15A and S15B). Moreover, we observed an increase in the level of ARF3 protein following AKT inhibition (Figure 9A and 9B), suggesting the existence of a TSC2/miR-6880-5p/ARF3 axis in the nuclear context. Collectively, these results suggested that the AKT signalling plays a critical role in modulating the TSC2-mediated transcriptional repression of miR-6880-5p.

**Figure 9:**
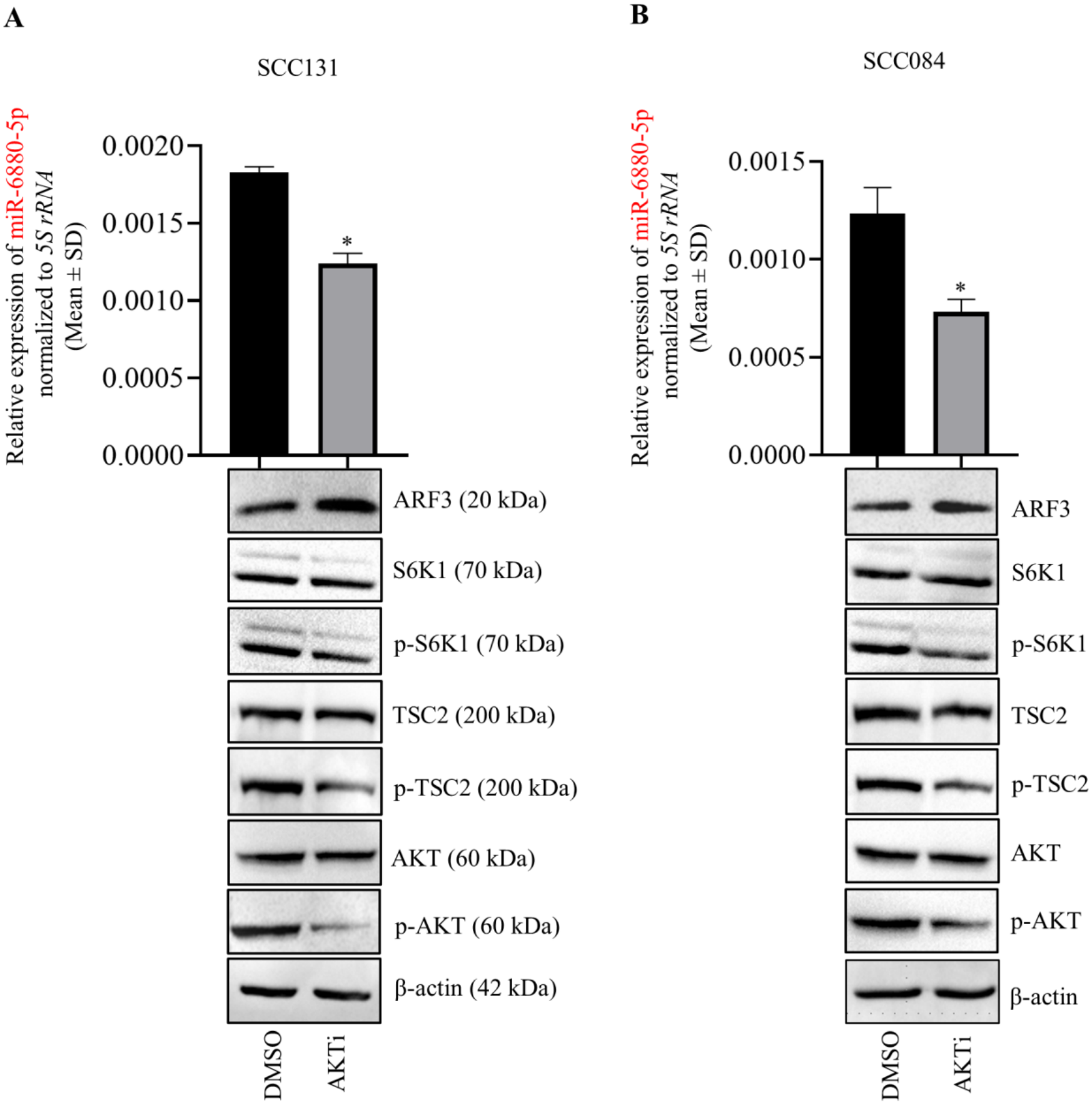
AKT inhibition downregulates miR-6880-5p expression in SCC131 and SCC084 cells. Note, the significantly decreased levels of miR-6880-5p transcript in SCC131 (A) and SCC084 (B) cells treated with AKTi compared to those treated with vehicle control DMSO. In contrast, the protein level of ARF3 is increased in cells treated with AKTi compared with those treated with vehicle control DMSO. Also note, the decreased levels of p-AKT, p-S6K1 and p-TSC2 in cells treated with AKTi compared to those treated with vehicle control DMSO. Each bar is an average of 3 technical replicates. *Abbreviation*: AKTi, AKT inhibitor VIII.

### 4.19. Regulation of miR-6880-5p by TSC2 is independent of MTORC1

To determine whether TSC2 regulates miR-6880-5p and ARF3 via the canonical MTORC1 signalling pathway, we treated SCC131 and SCC084 cells with rapamycin, a well-established MTORC1 inhibitor, or DMSO as a control, and assessed the levels of miR-6880-5p by the qRT-PCR analysis (Supplementary Figure S16). The results showed no significant change in the expression levels of miR-6880-5p in SCC131 and SCC084 cells treated with rapamycin compared to those treated with DMSO (Supplementary Figure S16A and S16B). Additionally, the Western blot analysis showed no difference in the levels of ARF3 protein between rapamycin-treated and DMSO-treated SCC131 and SCC084 cells (Supplementary Figure S16A and S16B), further confirming that the expression of ARF3 is not modulated by the MTORC1 signalling. These findings collectively suggested that the regulatory effects of TSC2 on miR-6880-5p and ARF3 occur through an MTORC1-independent mechanism. To confirm the functional efficacy of rapamycin in these experimental conditions, we assessed the phosphorylation status of key downstream targets of MTORC1 such as p-MTOR and p-S6K1. As expected, the rapamycin treatment led to a marked decrease in the levels of p-MTOR and p-S6K1 in both SCC131 and SCC084 cells (Supplementary Figure S16A and S16B) compared to those treated with DMSO, validating a successful inhibition of the MTORC1 activity.

## Discussion

The interplay between miRNAs and the transcription factors regulate diverse biological processes, including development, differentiation, and tumorigenesis (17,19). In this study, we demonstrate that TSC2 functions as a transcription factor that represses the expression of both miR-6880-5p and its host gene, *NCOR2*, through direct binding to the *NCOR2* promoter. Validation of our microarray data by qRT-PCR showed that miR-6880-5p was significantly upregulated following TSC2 knockdown and significantly downregulated upon TSC2 overexpression in SCC131 cells (Figures 1 and 2), confirming TSC2 as a negative regulator of miR-6880-5p. This TSC2-mediated repression of miR-6880-5p was abolished by deletion of the TSC2 nuclear localization signal (NLS) (Figure 2C), indicating that the regulation of miR-6880-5p by TSC2 is nucleus-dependent. These findings are consistent with the previously reported NLS-dependent repression of *EREG* by TSC2 (16).

To determine whether TSC2 directly regulates *MIR6880* transcription, we first attempted to identify its promoter. The Dual-luciferase reporter assay using a 499 bp putative promoter fragment of *MIR6880* predicted by the DBTSS or an extended larger 3031 bp upstream region failed to show any promoter activity (Supplementary Figures S1, S2 and S3), indicating that these regions are not the *MIR6880* promoter. Since *MIR6880* is located within an intron of *NCOR2* and both are transcribed in the same direction, we hypothesized that TSC2 co-regulates *MIR6880* and *NCOR2* via host gene promoter. Consistent with this, *NCOR2* expression increased following TSC2 knockdown and decreased upon TSC2 overexpression, whereas NLS deletion abolished this repression (Figure 3), mirroring the expression pattern of miR-6880-5p and supporting earlier observations for NLS-dependent regulation of *EREG* by TSC2 (16). We further identified and characterized a functional 602 bp *NCOR2* promoter predicted by DBTSS using dual-luciferase reporter assay (Supplementary Figures S4 and S5). Further, TSC2 repressed *NCOR2* promoter activity in a dose-dependent and NLS-dependent manner (Figure 4). The sequence analysis of *NCOR2* promoter region identified four consensus putative TSC2-binding regions, and ChIP-qPCR confirmed the direct binding of TSC2 at two sites (NCOR2R3 and NCOR2R4) (Figure 5), establishing TSC2 as a direct transcriptional repressor of both *NCOR2* and miR-6880-5p. This finding is consistent with previous observation showing that TSC2 binds to the promoter of an oncogene *EREG* and regulate its expression (16).

It is well known that the mechanism of miRNAs action involves the regulation of expression of the target gene(s). We identified ADP-ribosylation factor 3 (*ARF3)* as a direct gene target of miR-6880-5p (Supplementary Figure S7B). In our study, miR-6880-5p was found to bind to the 3’ untranslated region (UTR) of *ARF3* in a sequence specific manner, leading to its downregulation (Supplementary Figure S8C). Functionally, this interaction impacted several hallmarks of cancer. Our findings showed that miR-6880-5p acts as a positive regulator of cell proliferation in OSCC cells (Supplementary Figures S12). Interestingly, this effect contrasts with previous observations in prostate cancer cells, where miR-6880-5p has been reported to suppress cell proliferation (20). Moreover, our results showed that miR-6880-5p is a positive regulator of anchorage-independent growth and a negative regulator of apoptosis in OSCC cells (Supplementary Figures S13 and S14). Previous studies have reported that *ARF3* suppresses proliferation and promotes apoptosis in gastric cancer cells, supporting its role as a tumor suppressor (21). Consistent with these observations, our findings suggest that ARF3 inhibits the proliferation and anchorage-independent growth while promotes the apoptosis of OSCC cells (Supplementary Figures S12, S13 and S14). These effects are mediated, at least in part, through the direct and sequence-specific targeting of the 3’UTR of *ARF3* by miR-6880-5p (Supplementary Figures S8C, S12, S13 and S14).

We further observed that miR-6880-5p activated, whereas ARF3 suppressed, PI3K-AKT-MTOR signalling in OSCC cells (Figure 8B and 8C). Consistent with previous reports (21), ARF3 overexpression reduced AKT phosphorylation. Moreover, TSC2 increased ARF3 expression by repressing miR-6880-5p (Figure 7A and 7B), identifying a regulatory cascade in which the tumor suppressor TSC2 represses oncogenic miR-6880-5p, thereby relieving suppression of the tumor suppressor ARF3. Together, these findings establish a previously unrecognized nucleus-dependent TSC2/miR-6880-5p/ARF3 regulatory axis in OSCC.

AKT-mediated phosphorylation of TSC2 at Ser939 and Thr1462 promotes its cytoplasmic retention, thereby limiting its nuclear functions (15). Consistent with this mechanism, AKT inhibition increased nuclear accumulation of TSC2 (Supplementary Figure S15), accompanied by reduced miR-6880-5p expression and increased ARF3 protein levels (Figure 9). These findings further support the role of nuclear TSC2 as a transcriptional repressor and highlight the importance of its subcellular localization in tumor suppression. Recent studies have shown that TSC2 regulates miRNA expression and processing through MTOR signalling and interactions with components of the miRNA biogenesis machinery, including Drosha and Dicer (22,23). To determine whether regulation of the TSC2/miR-6880-5p/ARF3 axis depends on MTORC1, we treated OSCC cells with rapamycin. MTORC1 inhibition did not alter miR-6880-5p or ARF3 expression (Supplementary Figure S16), indicating that TSC2 regulates this axis independently of MTORC1 and supporting a predominantly nuclear mechanism.

In summary, the present study has identified *MIR6880* and *NCOR2* genes as transcriptional targets of TSC2. TSC2 binds to the *NCOR2* gene promoter and co-represses the expression of both miR-6880-5p and *NCOR2*, which is NLS-dependent and MTORC1-independent. The study has further showed that miR-6880-5p regulates proliferation, anchorage-independent growth, and apoptosis of OSCC cells by targeting the tumor suppressor *ARF3*. Collectively, these findings have provided further evidence for the role of TSC2 as a transcription factor, established a previously unrecognized TSC2/miR-6880-5p/ARF3 regulatory axis and highlighted miR-6880-5p and ARF3 as potential therapeutic targets for OSCC.

## Materials and methods

### Plasmid constructs

The functional characteristics of all constructs developed in this study are summarized in Supplementary Table S2. Wild-type constructs including pmiR-6880, p3’UTR-S, pARF3, p-Pr-MIR6880-F1, p-Pr-MIR6880-F2, and p-Pr-NCOR2 were generated using human genomic DNA or cDNA as templates along with gene-specific primers (Supplementary Table S2), following standard molecular biology protocols. The construct containing specific mutation (p3’ UTR-M) was created via site-directed mutagenesis using primers detailed in Supplementary (Supplementary Table S3), as described by Sambrook & Russell. (24). All constructs were verified for correct orientation and sequence integrity using an ABI PRISM A310 automated sequencer (Thermo Fisher Scientific, Waltham, MA, USA).

### Cell culture

The OSCC (Oral squamous cell carcinoma) cell lines SCC131 (UPCI-SCC-131) and SCC084 (UPCI-SCC-084) used in the study were a kind gift from Prof. Susane M. Gollin (University of Pittsburgh, PA, USA) and also purchased from Leibniz Institute DSMZ, Germany (https://www.dsmz.de/). Both cell lines were maintained in Dulbecco’s Modified Eagle Medium (DMEM) containing 10% fetal bovine serum (FBS) and 1X Antibiotic-Antimycotic solution (Sigma-Aldrich, St. Louis, MO, USA) under standard conditions at 37°C with 5% CO_2_.

### Transient transfection

The SCC131 or SCC084 cells were plated in 6-well dishes at a concentration of 2 × 10^6^ cells per well and transiently transfected with the desired construct(s) using Lipofectamine 2000 (Thermo Fisher Scientific, Waltham, MA, USA). After 48 hours of transfection, the cells were collected for further processing, which included either isolating total RNA with TRI-Reagent or preparing total protein lysates using CelLytic M Cell Lysis Reagent (Sigma-Aldrich, St. Louis, MO, USA).

### siRNA-mediated TSC2 knockdown

A pool of four siRNAs targeting the TSC2 transcript (SMARTpool; Cat# L-003029-00-0005) and a non-targeting control pool (Mock; Cat# D-001810-10-05) were purchased from GE Healthcare Dharmacon (Lafayette, CO, USA) (Supplementary Table S4). SCC131 cells were seeded at a density of 2 × 10^6^ cells per well in a 6-well plate. The cells were then transiently transfected with either 100 nM Mock siRNA or TSC2 siRNA pool using Lipofectamine 2000, following the manufacturer’s instructions. After 48 hours, the cells were collected for isolation of small RNA, total RNA, and protein as required for further experiments.

### Dual-luciferase reporter assay

For the dual-luciferase reporter assay, SCC131 cells (5 × 10^4^ per well) were seeded in 24-well plates and transfected with various constructs according to the experimental design. After 48 hours post-transfection, the assay was performed using the Dual-Luciferase® Reporter Assay System (Promega, Madison, WI). To account for transfection efficiency, the pRL-TK vector expressing Renilla luciferase was co-transfected as an internal control. The data are presented as relative light units (RLU), with each bar reflecting the mean of three independent biological experiments.

### *In silico* prediction of miR-6880-5p gene targets

Bioinformatic analyses were conducted to identify the potential gene targets of miR-6880-5p. Target prediction was carried out using multiple computational tools, including TargetScan Human8.0 (25), miRDB (26), microT-CDS (27) and miRWalk (28).

### Total RNA extraction and cDNA preparation

Total RNA was extracted with TRI-Reagent (Sigma-Aldrich, St. Louis, MO) and its concentration was measured using a NanoDrop 1000 Spectrophotometer (Thermo Fisher Scientific, Waltham, MA, USA). For cDNA synthesis, 2 µg of RNA was used as a template with the Verso cDNA Synthesis Kit (Thermo Fisher Scientific, Waltham, MA, USA) to generate first-strand cDNA.

### Quantitative PCR assay

qRT-PCR was used to determine the expression levels of miR-6880-5p, following the methodology described by Sharbati-Tehrani et al. (29). Primer sequences are listed in Supplementary Table S5. The amplification reactions were performed using the DyNAmo ColorFlash SYBR Green qPCR Kit on a QuantStudio3 Real-Time PCR System (Thermo Fisher Scientific, Waltham, MA). GAPDH and 5S rRNA were used as internal reference genes for normalization. Relative gene expression was calculated using the formula ΔCt =Ct(target gene)-Ct(reference gene), where Ct indicates the cycle threshold value. Each data point, shown as a bar representing normalized expression, reflects the average of 3 technical replicates.

### Western blot analysis

The total cell protein lysates were prepared using CelLytic M Cell Lysis reagent (Sigma-Aldrich, St. Louis, MO, USA). Proteins were separated by SDS-PAGE and transferred onto PVDF membranes (Pall Corporation, Port Washington, NY, USA; Cytiva, Marlborough, MA, USA). The membranes were probed with appropriate primary antibodies and detected using Immobilon Western chemiluminescent HRP substrate (Millipore, Billerica, MA, USA; Merck-Millipore, Darmstadt, Germany). Signal visualization was performed using a ChemiDoc imaging system equipped with a CCD camera (Bio-Rad, Hercules, CA, USA). Details of antibodies and their dilutions are provided in Supplementary Table S6.

### Cell proliferation assay

The rate of proliferation of OSCC cells were assessed using the trypan blue dye exclusion (30) and the BrdU incorporation (31) assays. In trypan blue dye exclusion assay, OSCC cells (2 × 10^6^ cells) were seeded in 6-well plates and transfected with the appropriate plasmid(s) using Lipofectamine 2000. After 24 h, cells were trypsinized, counted, and re-seeded at 4 × 10^4^ cells per well in 24-well plates in triplicate for each time point. Cells were allowed to adhere for 16-18 h at 37°C with 5% CO_2_. At 24 h intervals over four days, cells were harvested, resuspended in complete DMEM, and mixed 1:1 with 0.4% trypan blue. A 10 µL aliquot was loaded onto a haemocytometer, and viable (unstained) cells were counted under a microscope. Cell numbers were calculated as: cells/mL = average count in four quadrants × dilution factor × 10^4^. Viable cell counts were plotted over time.

The BrdU assay was performed using CHEMICON BrdU Cell Proliferation Assay Kit (Millipore Corporation, Billerica, MA, USA). Briefly, 2,000 cells per well were plated in triplicate in 96-well plates and transiently transfected with various plasmid constructs. BrdU labeling was performed on days 2, 4, and 6, followed by a 6-hour incubation in a humidified CO2 incubator. Subsequent steps were carried out according to the manufacturer’s protocol. Absorbance readings were taken at 450 nm using an Infinite 200 PRO Plate Reader (Tecan Group Ltd, Mannedorf, Switzerland). Each data point represents the mean absorbance from three independent biological replicates.

### Apoptosis

Apoptosis in cells transfected with the specified constructs was measured using the CaspGLOW Fluorescein Active Caspase-3 Staining Kit (Biovision, Mountain View, CA). Following transfection, cells were incubated with the FITC-DEVD label, and the remaining procedure was carried out according to the manufacturer’s instructions. Fluorescence intensity was recorded using an Infinite 200 PRO plate reader (Tecan Group Ltd, Mannedorf, Switzerland). Each data point representing caspase-3 activity reflects the average of three biological replicates.

### Anchorage-independent growth assay

The capacity of cells to grow without attachment was evaluated using the soft agar colony formation assay. Following transfection with the relevant constructs, cells were collected and 10,000 cells were suspended in 1 mL of 0.4% Noble Agar (Difco, Mumbai, India) mixed with culture medium, then plated in 35 mm dishes. After a 14-day incubation period, colonies were visualized using a Leica Inverted Microscope Dmi1 (Leica Microsystems, Wetzlar, Germany) and quantified with OpenCFU software (https://opencfu.sourceforge.net/). The values shown represent the average colony count per microscopic field from three biological replicates.

### ChIP-qPCR

ChIP-qPCR was carried out using the SimpleChIP® Enzymatic Chromatin IP kit (magnetic beads) following the manufacturer’s protocol. Briefly, 2 × 10^6^ SCC131 cells were seeded in a 60 mm dish. When the cells reached about 90% confluency, they were cross-linked with 37% formaldehyde. The chromatin was then isolated and used for three immunoprecipitation (IP) reactions with TSC2, IgG, and H3 antibodies. For each reaction, 5-10 μg of digested, cross-linked chromatin was used. After the pulldown step, the samples were reverse cross-linked, and DNA was purified. This DNA served as the template for ChIP-qPCR. Primers were designed to target regions containing TSC2 binding regions to examine TSC2 enrichment at the *NCOR2* promoter (Supplementary Table S7). The IgG-ChIP sample was used as a negative control to compare fold enrichment with the TSC2-ChIP sample.

### Treatment of cells with AKT inhibitor VIII or rapamycin

For both the treatments, 2 × 10^6^ SCC131 or SCC084 cells were seeded in 6-well plates. The cells were treated with either 58 nM AKT inhibitor VIII (AKTi) for 24 hours or 100 nM rapamycin for 6 hours. DMSO was used as the vehicle control in both cases. After the treatment period, cells were collected, and total RNA and protein were isolated for further experiments.

## Statistical analysis

All the experimental data (bar graphs and line diagrams) were plotted using the GraphPad Prism 8 software (https://www.graphpad.com/). The comparison between any two experimental data sets was performed by calculating the statistical significance using the student’s t-test with Welch correction in the GraphPad Prism 8 software. The difference between the two data sets was considered significant when the P-values were ≤0.05 (\**), <0.01 (\*\**), <0.001 **(\*\*\***), <0.0001 (****) or non-significant (ns) when the P-value was >0.05.

## Author contribution

MK designed and carried out all experiments, performed data analysis, prepared the manuscript, and generated the figures. SG assisted in the ChIP and cell proliferation assay. AK supervised the project, secured funding and resources, and revised the final manuscript. All authors reviewed and approved the final version of the manuscript.

## Conflicts of interest

The authors declare no conflict of interest

## Data availability statement

All data are available in the manuscript or available upon request.

## Funding information

This work was financially supported by a UGC Fellowship to MK and a grant (#BT/ PR43066/MED/2355/2021) from the Department of Biotechnology, New Delhi, to AK.

## Notes

### Competing Interest Statement

The authors have declared no competing interest.

