## Supplementary Figures and Tables for "Nuclear TSC2 functions as a transcription factor to repress miR-6880-5p in Oral Squamous Cell Carcinoma"

**A**

**5’** TTTTCTGAATTAGATGGTAAGATGCTTGCATCCGTTTTATGACCGCCTGTATTCACAGTGTCTAGAACAGTGC
CTGGCACCTAGTAGCTGCTTAATCAGAAGTTTTGGAATGATGCAAGGAATGAATGAACGAATGAGTGGGATG
GGTCAAACCATGACGCACAGAGTCTGGCAGGTTACAGTCAGGAGGGCAGTTTCACTCTGGGAGCAGAGGGG
**+1** → **TSS**
ATGTGGATTTATCCCAGGGCAATGGGGACTCATCGAGGG**T**GGTGGAGGAAGAGGGCAGCTCCCATGACTGC
CTGACCGCCTTCTCTCCTCCCCCAGGTCCACCTCCACTCCTCACCCGTTCGCCCGGCTGCCACATTCCCACCTG
CCACCCACTGCCCACTGGGCGGCACCCTCGATGGGGTCTACCCTACCCTCATGGAGCCCGTCTTGCTGCCCAA
GGAGGCCCCCCGGGTCGCCCGGCCAGAGCGGCCCCGAGCAGACACCGGCCATGCCTTCCTCGCCA **3’**

**B**

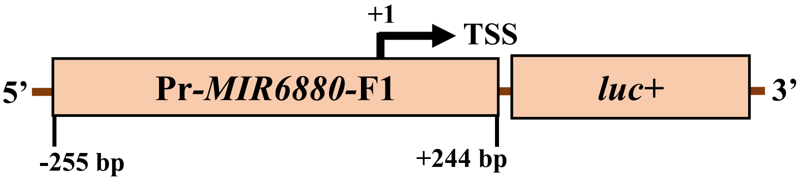


**C**

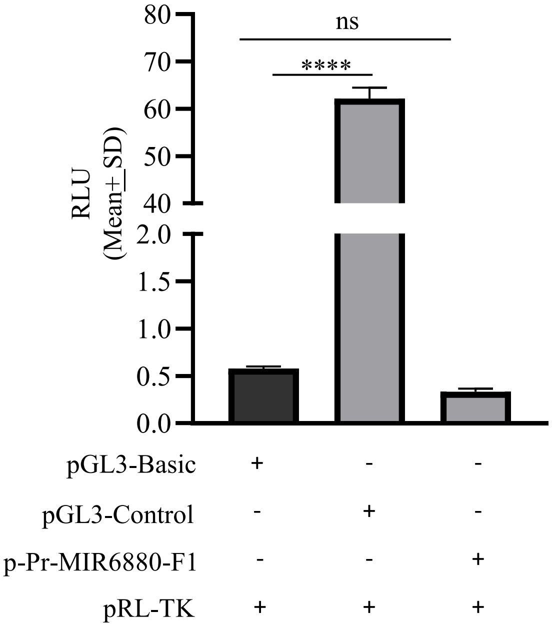


**Figure S1: Characterization of the intronic *MIR6880* gene promoter.** (A) The putative promoter sequence of the intronic *MIR6880* gene predicted by the DBTSS database. TSS represents the transcription start site and is numbered as +1, and the rest of the sequence is numbered relative to it. (B) Diagrammatic representation of the clone pPr-*MIR6880*-F1 harboring the putative *MIR6880* promoter sequence in the pGL3-Basic vector upstream to the luciferase gene. (C) The dual-luciferase reporter assay for the clone p-Pr-*MIR6880*-F1 in SCC131 cells. Note, no promoter activity was observed for the clone p-Pr-*MIR6880*-F1 harbouring the putative promoter sequences. The pGL3-Basic construct lacking any promoter acted as a negative control. The pGL3-control construct harbours the SV40 promoter and was used as a positive control. Each bar is an average of 3 biological replicates. *Abbreviation*: RLU, Relative light unit.

**A**

**5’** GTGGATGGGTGGTCAGTAGGAGGATGAGCAGATAAGAGGATGCTTGGTGGGAGGTATATGGGAGGTGGGTGGGTG
GGCAGATGTGTGGGGGTAGAAGAATAGACTATGTGTGAGTAGTGGATGGGTGGGTGGTCGGGTTAGGTGGGTGTG
**TFIIB**
TGGGTCAGTGGGAAGTTAGGTTAGCTGCGTGGGTGGATGGATGGATGGATGGGGGGGTGGTCGGGTTAGGTGGGT
GGGTGGGTCAGTGGAAAGATAGATGGCTGGGTTAGCTGGTTGGATGGGTGGATGATCAGGTTTGGTAGGTAGGTG
GGTGGGTGGAAGGATAGATGGCCGGGTTAGCCAGATAGGTGGTTGGGTTAGGTGGGTAGGTGGGTCAGTGGGAGG
ATAGATGGTTAGGTTAGCTGGGTGGGTGGATGGATGGATGGGTGGGTGATAGGGTTAGGTAGGTAGGTGGGTGGG
TGAGAGGATAGATAGCTGGGTTAGCTGGGTGGATGGATGGGTGGGTGGTCACGTTAGGTAGGTAAGTAGATGGGC
AAAAGGATAGATGGCCAAGTTAGCTGTGTGGGTGGGTGGGTGGTAGGTAGGTAGGTAGGTAGGTAGGTAGGTAGG
TAGGTGGCTAAGAGGATAAATGACTGAGTTAGCCAGATGGATGGATGGATGGATGGATGGATGGATGGATGGGCA
GGTGGTTGGGTTAGGTAGGTAGGTGGGTGGGTGAGAGGATAGATGACTGGCTTAGCTGGGTGGGTGGGTGGGTGG
GTGGTAGGTAGATCGGGTTAGGTAGGTAGATGGGTGGGTAAGAGGATAGATGGCTGGGTTAACTGGGTGGATGGA
TGGATGGGTGGGTGGGTGGTTGGGTTAAGTAGGTAGGTAGGTGGGAGGAAGGATAGATGGCCAGATTAGCCATGT
GGATGGATGGATGGGTGGGTGGCTGAGTTAGGTAGGTAGGTGGGTGGGTGAGAGTATAGACGCTGGCTTAGCTGG
GTGGGTGGATGGGTGGGTGGTAGGGTTGTGGGTTAAATTTGGTTTTTGGGGTTTTGGCCCCTTAGGGAGGTAGGTG
GGTGGGTGAGAGTATAGATGGCTGGGTTAGCTGGGTGGGTGGGTGGATGGGTGGGTGGTAGGGTTAGGTGGATGA
TGGAATGGATGGTTGGATGAGTAATTGTGGGGATGAGTGGATGGAGGCCCCAGTGGATGGACGATGAGTTGGGCG
GTGGGATGAGTAGATGGGGAGGTTGTTTGGTTTGAGAATAGAATCTGTGGAGAGGGAGAGACTGAATGGGGACTG
TGAGGAAAGACTTTCCCGGTCCCCCACATTTAGCAAGGCCAGCAAGGAAAAGAGGTGTCCCTCTTGCCTGGACAAA
GTCCCAAGTTTCTCTGAGATGGGAGAGGCCCCTGAGTGCCCTCTGGTGACACACACTCCAGAGACTGTGGGCAGAG
CTGCTTCACCAGGGGGGTGGGGTCACACCTCAACACCCTTCCCTGCCCGGAACCTTTTTTTTTTTTTTTTTTTGATGG
AGTTGTACTCTGTCGCCCAGGCTGGAGTGCAGTGGTACGATCTCTGCCTTTACTGCAACCTCCACCTCCTGGGTTCA
AGTGATTCTCCTGCCTCAGCCTCCCAAGTAGCTGCAGTTACAGGCACGTGCAACCACACCCGGCTAATTTTTATATT
TTTAGTAGAAATGCGGTTTCACCACGTTGGCCAGGCTGGTCTCAAACTTCTGACCTCAAGTGATCTGCCTGCCTCAG
CCTCCCAAAGTGCCGGGATTACAGGCGTGCGCCACCGCACTCAGCCTCCAGGACCTATTTAGAGGCAACTTACTCC
TCCAAAATGAATTTTCATTCAAAAAAGTACTTGTGCCCCAACTTGCCGCTTGGATGCCTGAAGTCATACCTCCCCTA
ATCATTATTTCAATTATGAAAAATGGCATCGTTTCCCAAAAGCAGTGGCGACTTTGTCACCCCTGACTCAGACCCAG
CAGGTGCATGAAGCACTAATCCCTGGCTGTGGGGAGCAGGGTTCCGCACACAGGCTCTGTGGGATATGCCCGTGAC
**TFIID**
AGCCGATTCAAAAATATAATGGAGAAAACGAGTGCCTGCCCACTGCCCGCTCATGAATGAGGCTCTGGGAGGTAG
AGTTAGCGAGAGATGGGGGTGCCCCCATGGAAACGCAGGGCTCCGGGAAGGCCACGTGGGTGGAGCAGCCGGCTC
CTGTTCCAGCCCCAGCCCTGTGCAGGGGCAGCTGTGCCCCAGCTTCTCACTCACAGAGCTGGGAACAGCAGCTTTC
TCTGTTCTCAACGCCCACCCTGGCCGCCCCCTGGCATCCTTCCCCTTGCTCTCTCACTCCTCACGTGGCTTTTTTAGC
TCTTCGGGTATCCTGAGCAGGCCCAGCTCCCTCATGTGCCCCCTCCCTGAAGACCTCCTAGCCCTGCCTCAGCTTCC
TTGCCGTTCTCTCCTGGTACCTCATTGACTACCTCCACACAGTTACCAGGCTCTGTAGAGCTTGGGATATCTGTTAAT
GTGATCGTAGTCTGTTTTCTGAATTAGATGGTAAGATGCTTGCATCCGTTTTATGACCGCTGTATTCACAGTGTCTA
GAACAGTGCCTGGCACCTAGTAGCTGCTTAATCAGAAGTTTTGGAATGATGCAAGGAATGAATGAACGAATGAGT
GGGATGGGTCAAACCATGACGCACAGAGTCTGGCAGGTTACAGTCAGGAGGGCAGTTTCACTCTGGGAGCAGCAG
**+1 TSS**
GGGATGTGGATTTATCCCAGGGCAATGGGGACTCATCGAGGG**T**GGTGGAGGAAGAGGGCAGCTCCCATGACTGCC
TGACCGCCTTCTCTCCTCCCCCAGGTCCACCTCCACTCCTCACCCGTTCGCCCGGCTGCCACATTCCCACCTGCCACC
CACTGCCCACTGGGCGGCACCCTCGATGGGGTCTACCCTACCCTCATGGAGCCCGTCTTGCTGCCCAAGGAGGCCC
CCCGGGTCGCCCGGCCAGAGCGGCCCCGAGCAGACACCGGCCATGCCTTCCTCGCCACTAAGCAAATTGCATG **3’**

**B**

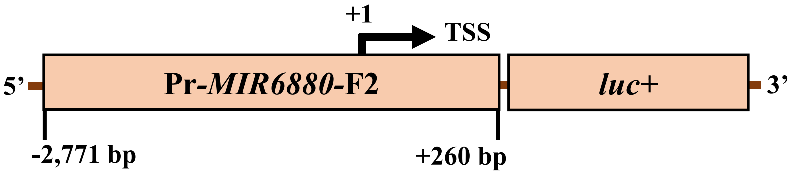


**Figure S2: Putative promoter sequence for the intronic *MIR6880* gene.** (A) The promoter region of intronic *MIR6880* predicted by the DBTSS database along with the extended upstream sequences retrieved from the UCSC Genome Browser. TSS represents the transcription start site and is numbered as +1, and the rest of the sequence is numbered relative to it. The promoter sequences highlighted in purple color are the putative promoter sequence predicted by the DBTSS database. The binding sites for general transcription factors are highlighted in yellow color. (B) Diagrammatic representation of the clone p-Pr-*MIR688*0-F2 harboring the extended upstream sequences along with the putative promoter sequence predicted by the DBTSS database in the pGL3-Basic vector upstream to the luciferase gene.

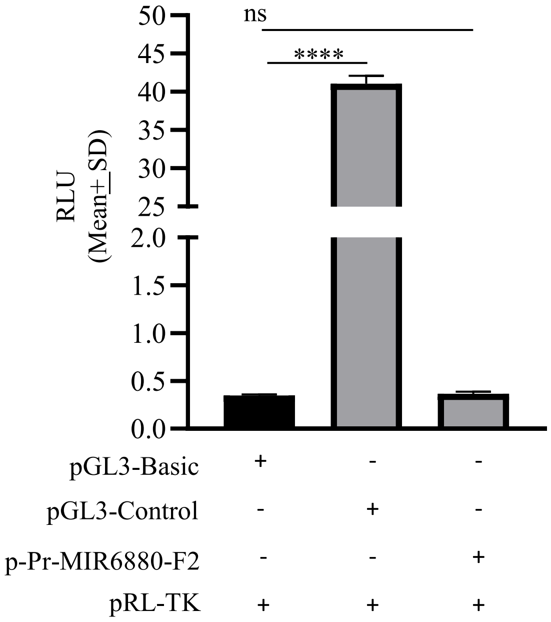



**Figure S3: The dual-luciferase reporter assay for the putative *MIR6880* promoter fragment in SCC131 cells.** Note, no promoter activity was observed for the construct p-Pr-*MIR6880*-F2, harbouring the putative promoter sequences. The pGL3-Basic construct lacking any promoter acted as a negative control. The pGL3-Control construct harbours the SV40 promoter and was used as a positive control. Each bar is an average of 3 biological replicates. *Abbreviation*: RLU, Relative light unit.

**A**

**5’** AGAAACTCGGCGTCGCGCCCAAGTGTGTGCGTGCGTGTCTGTGTGTGTGGCGGGCGTGCGCGCGCGAGT
GGGGACGCGCAGGGCCGGAGGCCGAGCCACCGCCTCCCGGGCTCGCGCCCCGCCCCCTCCTCCCCCTCC
CGCCGCCGCCGCCGCCGCCGCCGCCGCCACCGCCGCCGCGGCCGCCGGGGAGCGCGGAGCCGCGGGCA
GGCCGGGCCGCACCGGAGCCCCGCGTCCGCCGGCGCCCCGCCCGAGCCCTGCGCCCGCGCCCTGCGCTC
+1 → **TSS**
CGCGATGCGCGCCAACTTGCGGGCCGGGGACCCAGGGCCGGCGCCCTAGGAGGCGGCG**G**CGGGAGGA
TCGCGTCCCGACCCGAGGCCGGGCCTGCTGCGCGCCCCCAGCCCGATCGGCACCGCCACTTGCCTGAGC
GCCCCGGCGGCCCGAGCGCGCCCCAAGCCCGGGCGCCACCGCTGCCACCTCCGCGAGGTGAGTTGGGG
CCGAGGGTCCCCGCGAAGGGCGGGGGGAGGCGCGGAGCGCCTTCCGGGGGATCCGGGGAGGATCGGG
CGGCGCACGCGGCGGAGTTGGCGGGGCCCCTGCACTCCCGAGTTGGCGCTCTCGGG **3’**

**B**

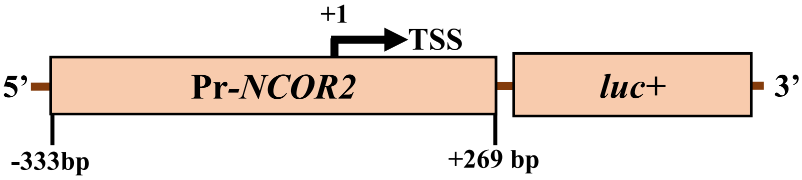



**Figure S4: Putative promoter sequence of the *NCOR2* gene.** (A) Putative promoter sequences of the *NCOR2* gene predicted by the DBTSS database. TSS represents the transcription start site and is numbered as +1, and the rest of the sequence is numbered relative to it. (B) Diagrammatic representation of the clone p-Pr-NCOR2 harboring the putative *NCOR2* promoter sequence in the pGL3-Basic vector upstream to the luciferase gene.

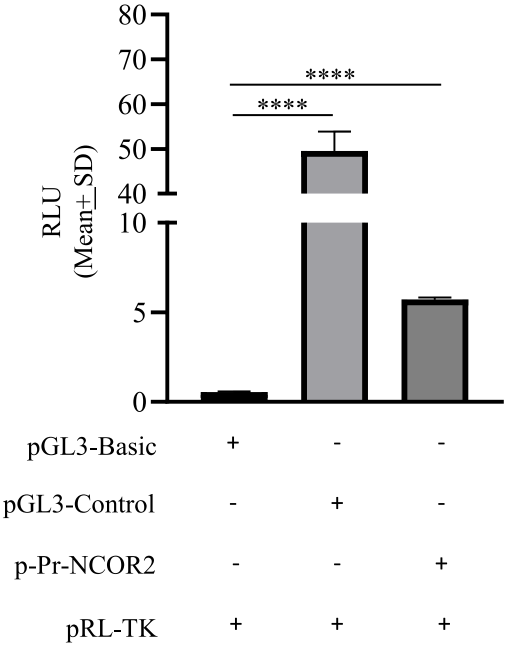


**Figure S5: The dual-luciferase reporter assay for the putative *NCOR*2 promoter fragment in SCC131 cells.** Note, a significant promoter activity for the putative promoter fragment. The pGL3-Basic was used as a negative control. The pGL3-control with the SV40 promoter was used as a positive control. Each bar is an average of 3 biological replicates. *Abbreviation*: RLU, Relative light unit.

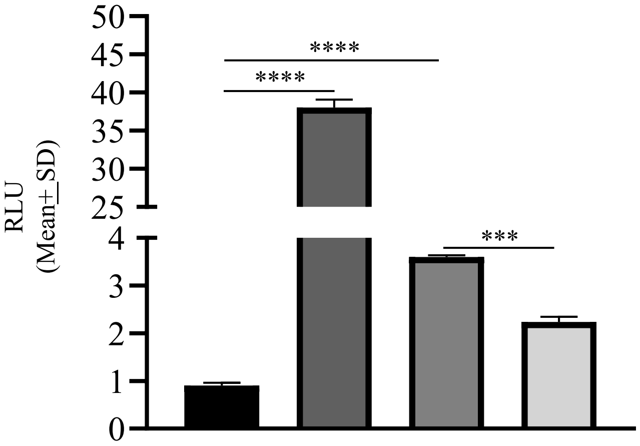



| | | | | |
|---|---|---|---|---|
| pGL3-Basic | + | - | - | - |
| pGL3-Control | - | + | - | - |
| p-Pr-NCOR2 | - | - | + | + |
| pcDNA3.1**(+)** | + | + | + | - |
| pTSC2 | - | - | - | + |
| pRL-TK | + | + | + | + |

**Figure S6: TSC2 overexpression supresses the *NCOR2* gene promoter activity in SCC131 cells.** For the dual-luciferase reporter assay to assess the effect of TSC2 overexpression on the *NCOR2* gene promoter activity, SCC131 cells were co-transfected with a luciferase reporter construct containing the *NCOR2* promoter (p-Pr-NCOR2) and pTSC2 or vector control. Cells with p-Pr-NCOR2 and pTSC2 exhibited significant reduction in the luciferase activity compared to those with p-Pr-NCOR2 and the vector control. Each bar is an average of 3 biological replicates. *Abbreviation*: RLU, Relative light unit.

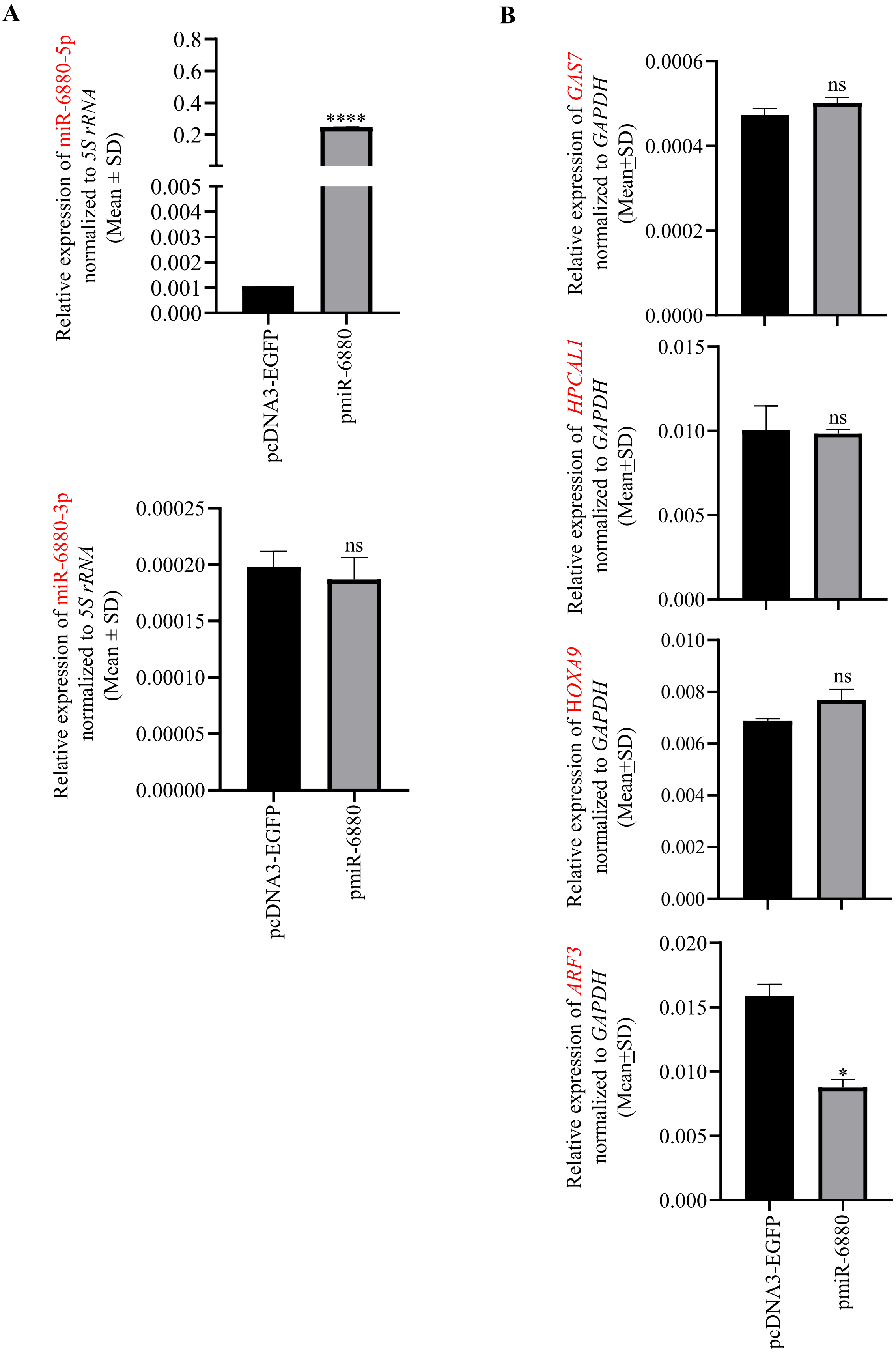



**Figure S7: Identification of candidate target genes of miR-6880-5p in SCC131 cells**. (A) The qRT-PCR analysis showing a significant upregulation of miR-6880-5p in pmiR-6880 transfected cells compared to the vector transfected cells, while the level of miR-6880-3p remains unchanged between pmiR-6880 and the vector transfected cells, suggesting that pmiR-6880 generates only miR-6880-5p. (B) The qRT-PCR analysis to assess the transcript levels of *GAS7*, *HPCAL1*, *HOXA9*, and *ARF3* in cells transfected with pmiR-6880 or the vector. Note, no significant change in the transcript levels of *GAS7*, *HPCAL1*, or *HOXA9* in cells transfected with pmiR-6880 compared to those transfected with the vector, whereas a significant downregulation in the level of the *ARF3* transcript is observed in cells transfected with pmiR-6880 compared to those transfected with the vector, suggesting it as a likely target of miR-6880-5p. Each bar is an average of 3 technical replicates.

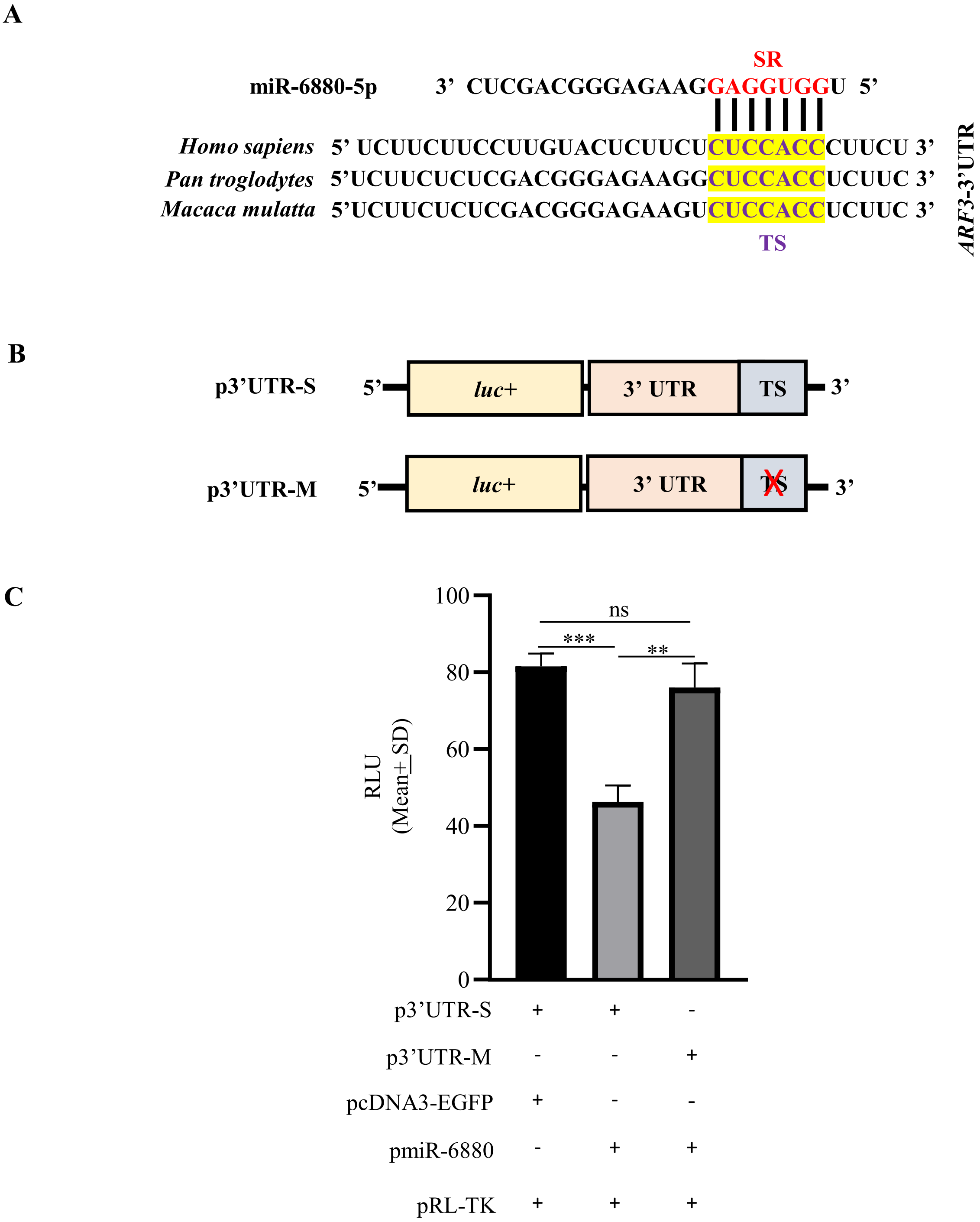


**Figure S8: Confirmation of a direct interaction between miR-6880-5p and the 3’UTR of *ARF3* by the dual-luciferase reporter assay.** (A) Conservation of a putative target site (TS) for the miR-6880-5p seed region (SR) in the 3’UTR of *ARF3* across species. (B) Schematic diagrams of constructs with the 3’UTR of *ARF3* in the pMIR-REPORT vector. The ‘X’ indicates the mutated TS in the 3’UTR of *ARF3*. (C) The dual-luciferase reporter assay using different constructs in SCC131 cells. Note, the reduced luciferase activity in cells co-transfected with p3’UTR-S and pmiR-6880 compared to those co-transfected with p3’UTR-S and pcDNA3-EGFP. Each bar is an average of 3 biological replicates. *Abbreviation*: RLU, Relative light unit.

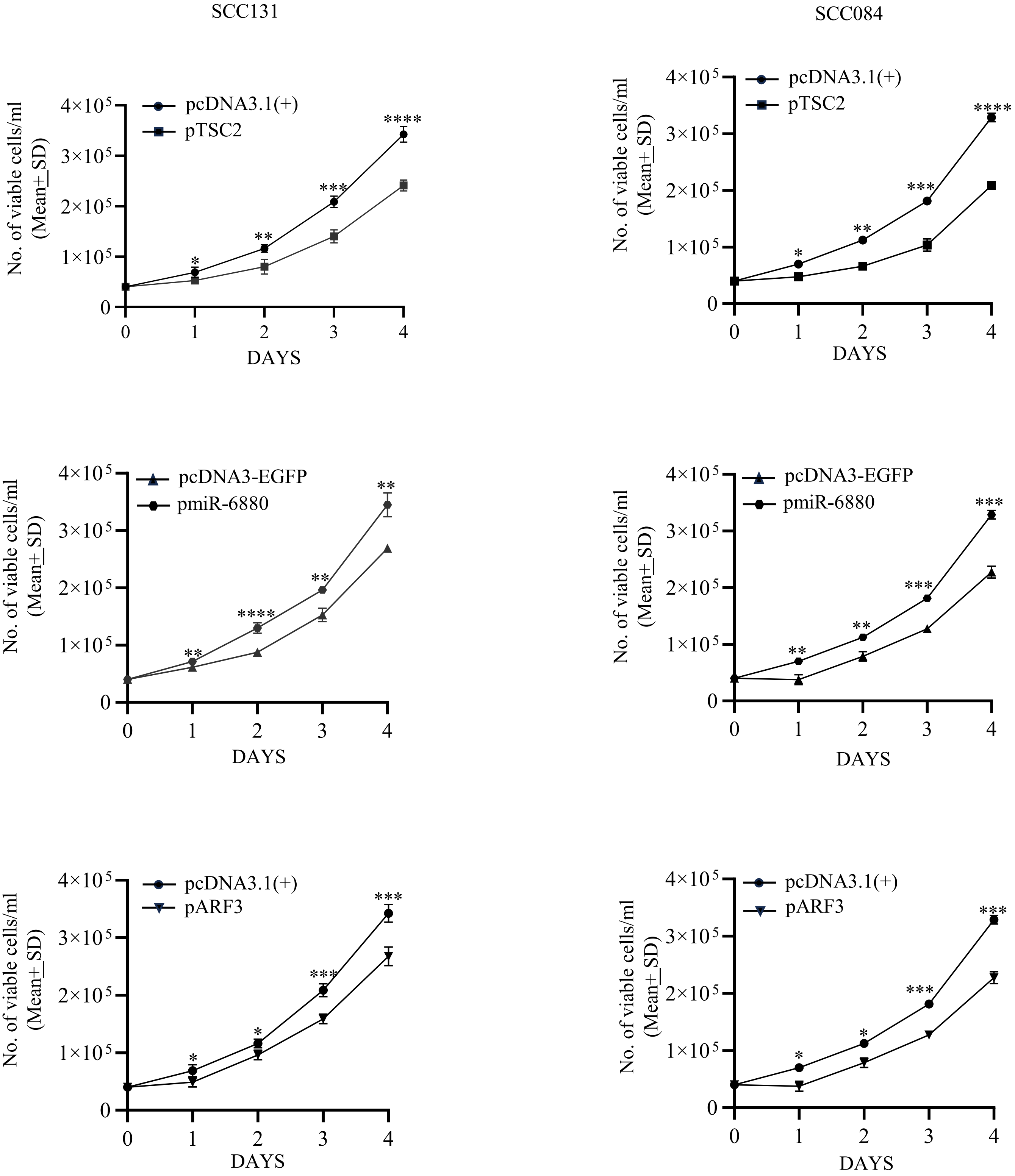


**Figure S9: Effects of TSC2, miR-6880-5p and ARF3 on proliferation of OSCC cells by the trypan blue dye exclusion assay**. Proliferation of SCC131 and SCC084 cells was determined following transfection with plasmids encoding TSC2 (pTSC2), miR-6880-5p (pmiR-6880), and ARF3 (pARF3), along with the vector [pcDNA3.1(+)]. Note, the overexpression of miR-6880-5p significantly enhances the rate of proliferation of cells from both cell lines. In contrast, cells transfected with pTSC2 or pARF3 exhibit a significant reduction in proliferation rates. Each bar is an average of 3 biological replicate.

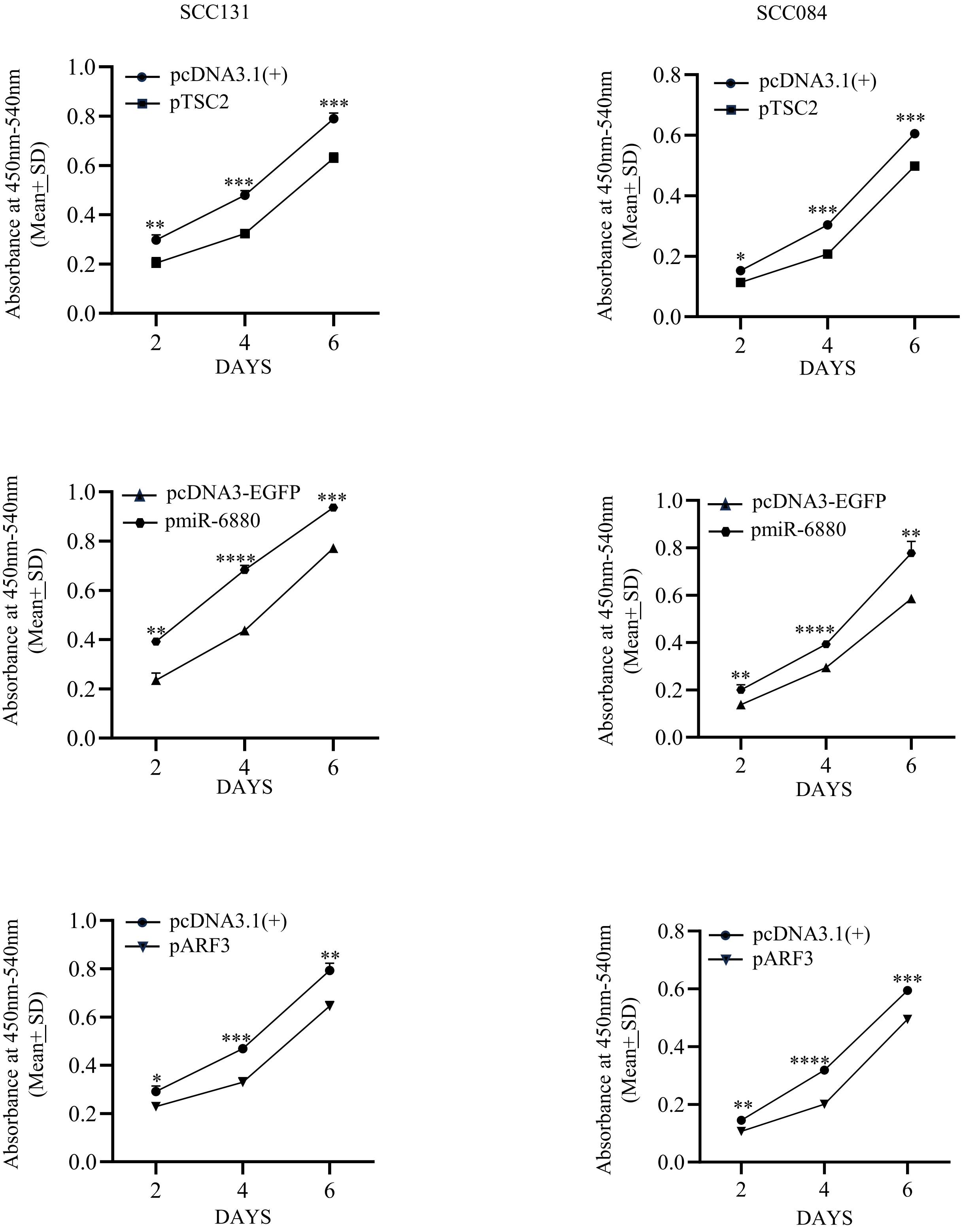


**Figure S10: Effects of TSC2, miR-6880-5p and ARF3 on proliferation of OSCC cells by the BrdU incorporation assay.** Cell proliferation rates of SCC131 and SCC084 cells were quantitatively evaluated following transfection with pTSC2, pmiR-6880, pARF3, and the vector [pcDNA3.1(+)]. Note, overexpression of miR-6880-5p leads to a significant increase in DNA synthesis, indicative of an enhanced proliferation of cells from both cell lines. In contrast, transfection of cells with pTSC2 or pARF3 results in a significant decrease in the BrdU incorporation, pointing to their inhibitory effects on cell proliferation. Each bar is an average of 3 biological replicates.

**A**

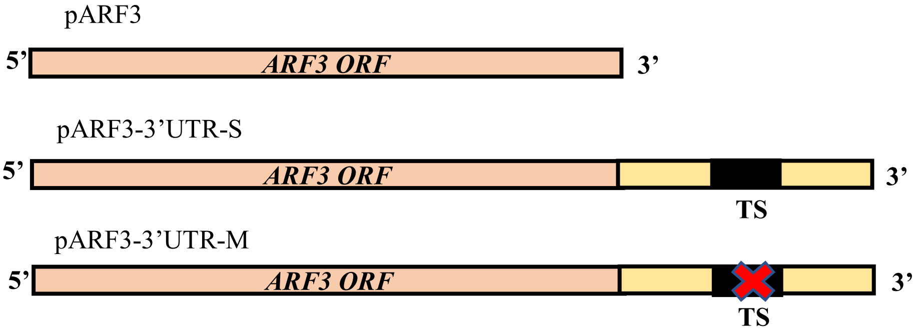


**B**

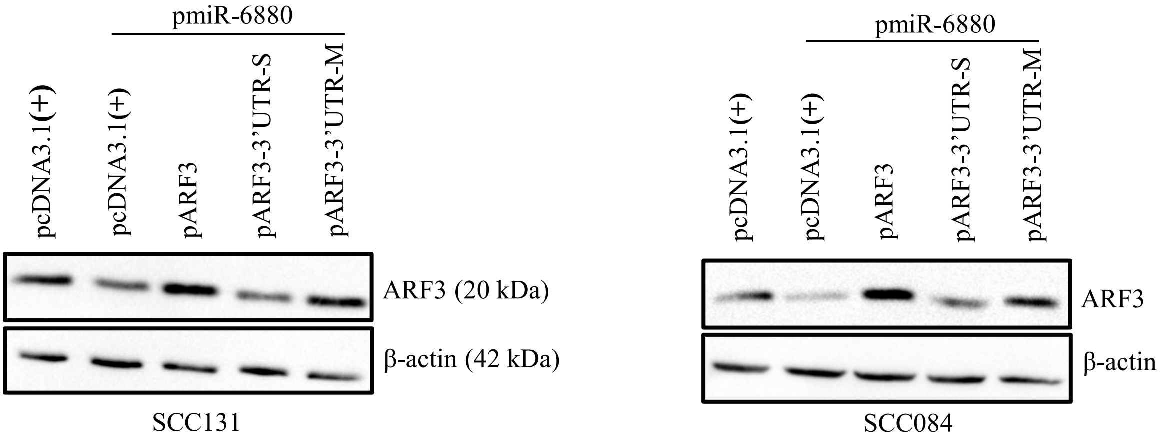


**Figure S11: Expression of ARF3 depends on the presence or absence of its 3’UTR.** (A) Schematic representation of three *ARF3* constructs generated in the pcDNA3.1(+) vector: pARF3 with a complete *ARF3* ORF, pARF3-3’UTR-S containing a complete *ARF3* ORF along with its wild-type 3’UTR in a sense orientation, and pARF3-3’UTR-M harboring a complete *ARF3* ORF with a mutated 3’UTR in a sense orientation. (B) The Western blot analysis to determine the ARF3 expression in cells transfected with the vector or co-transfected with pmiR-6880 and different ARF3 constructs or the vector. Note, a reduced level of ARF3 in both SCC131 and SCC084 cells co-transfected with pmiR-6880 and pARF3-3’UTR-S compared to those co-transfected with pmiR-6880 and pARF3.

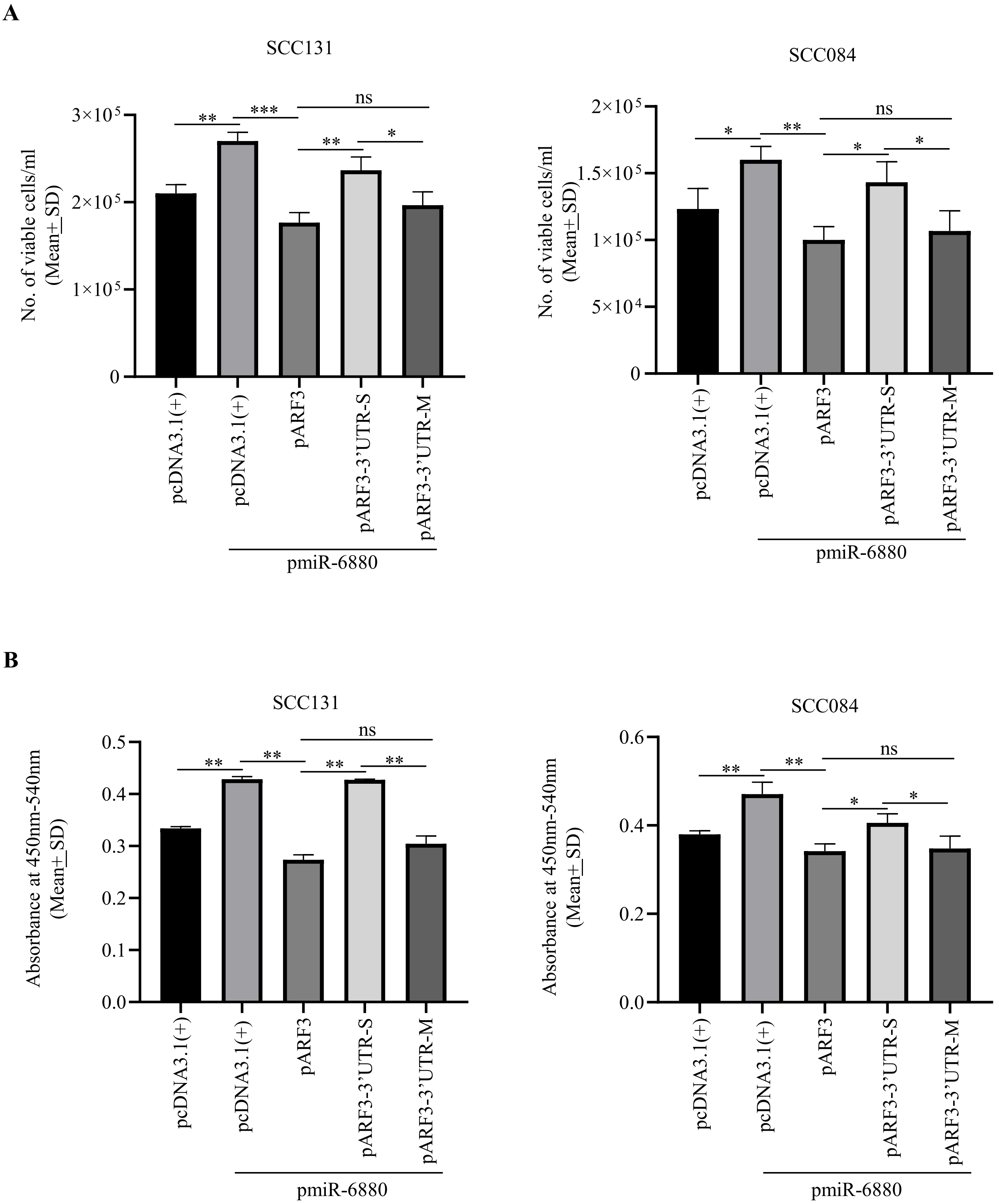



**Figure S12: Effect of miR-6880-5p on proliferation of OSCC cells by targeting the 3’UTR of *ARF3*.** (A) The quantitative analysis of proliferation of SCC131 and SCC084 cells transfected with the vector or co-transfected with pmiR-6880 and different *ARF3* constructs or the vector by the trypan blue dye exclusion assay. Note, a significant increase in the rate of proliferation of cells co-transfected with pmiR-6880 and pARF3-3’UTR-S as compared to those co-transfected with pmiR-6880 and pARF3. (B) The quantitative analysis of proliferation of SCC131 and SCC084 cells transfected with the vector or co-transfected with pmiR-6880 and different *ARF3* constructs or the vector by the BrdU incorporation assay. Note, a significant increase in the BrdU incorporation in cells co-transfected with pmiR-6880 and pARF3-3’UTR-S compared to those co-transfected with pmiR-6880 and pARF3. Each bar is an average of 3 biological replicates.

**A**

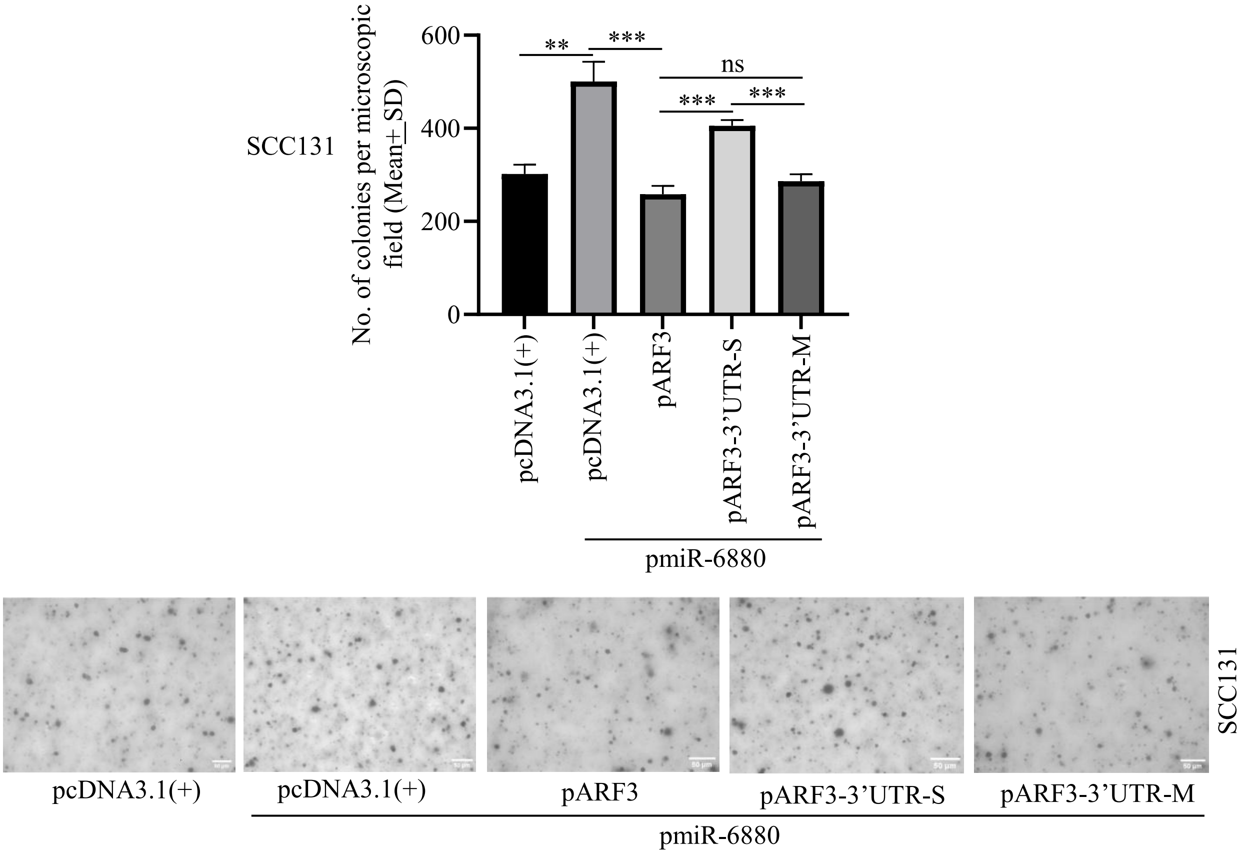


**B**

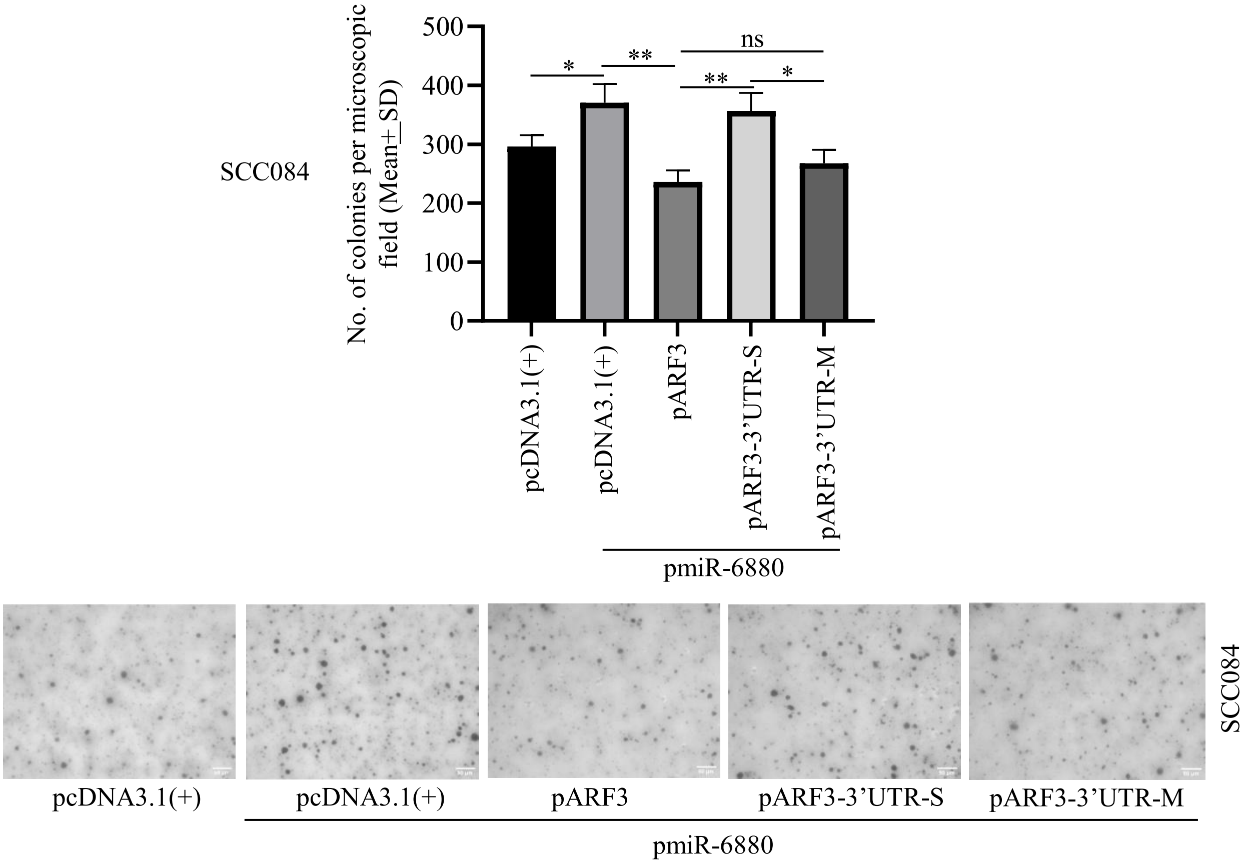


**Figure S13: Effect of miR-6880-5p on anchorage-independent growth of OSCC cells by targeting the 3’UTR of *ARF3*.** The quantitative analysis of anchorage-independent growth of the colonies of SCC131 (A) and SCC084 (B) cells transfected with the vector or co-transfected with pmiR-6880 and different *ARF3* constructs or the vector. Microphotographs of the colonies are shown below the quantitative data. Note, a significant increase in the number of colonies in cells co-transfected with pmiR-6880 and pARF3-3’UTR-S as compared to those co-transfected with pmiR-6880 and pARF3. Each bar is an average of 3 biological replicates.

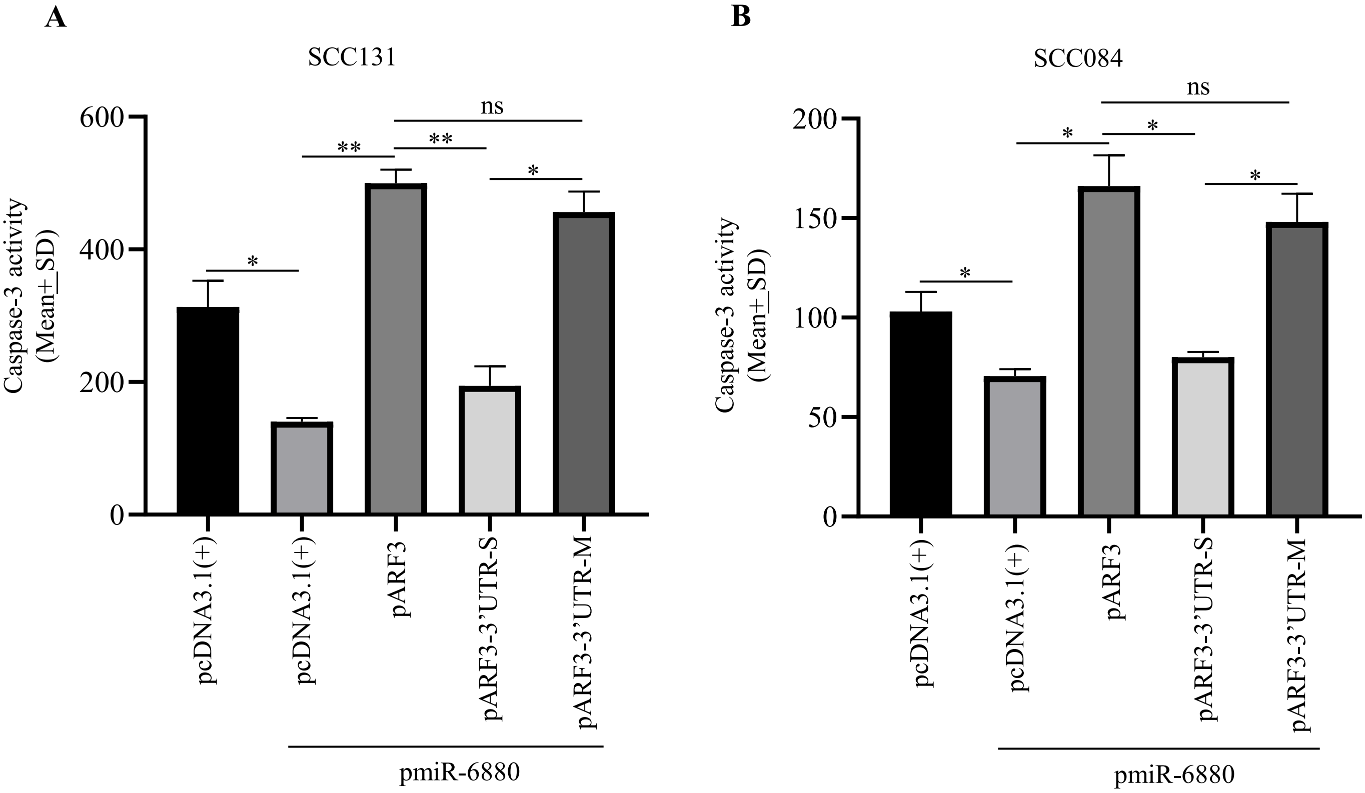


**Figure S14: Effect of miR-6880-5p on apoptosis of OSCC cells by targeting the 3’UTR of *ARF3*.** The quantitative analysis of apoptosis of (A) SCC131 and (B) SCC084 cells by the Caspase-3 assay. Note, a significant decrease in the Caspase-3 activity in cells co-transfected with pmiR-6880 and pARF3-3’UTR-S as compared to those co-transfected with pmiR-6880 and pARF3. Each bar is an average of 3 biological replicates.

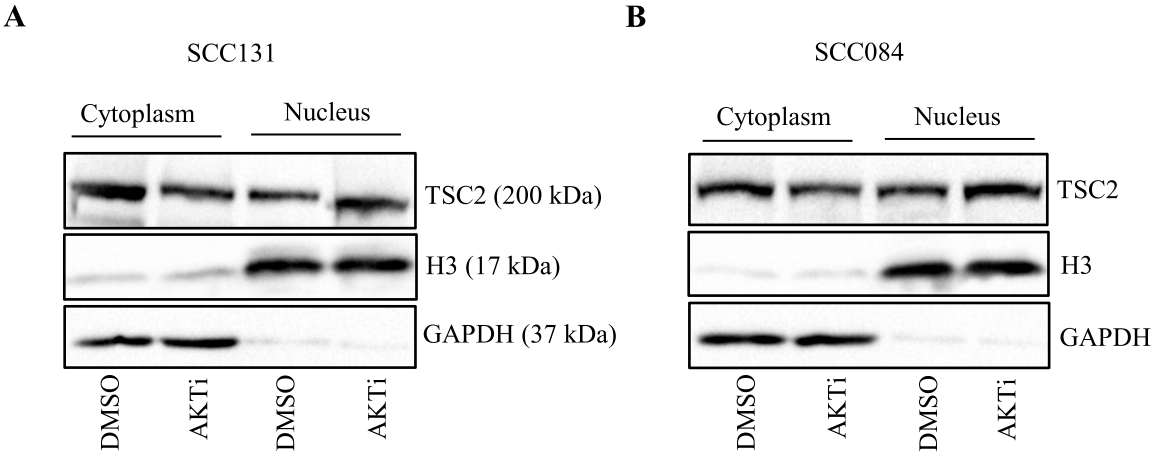



**Figure S15: Nuclear-cytoplasmic distribution of TSC2 following the AKTi treatment of SCC131 and SCC084 cells.** Note, the increased nuclear translocation of TSC2 following AKTi treatment of (A) SCC131 and (B) SCC084 cells compared to vehicle control DMSO treated cells. GAPDH and Histone H3 were used as markers for cytoplasmic and nuclear fractions, respectively. *Abbreviation*: AKTi, AKT inhibitor VIII.

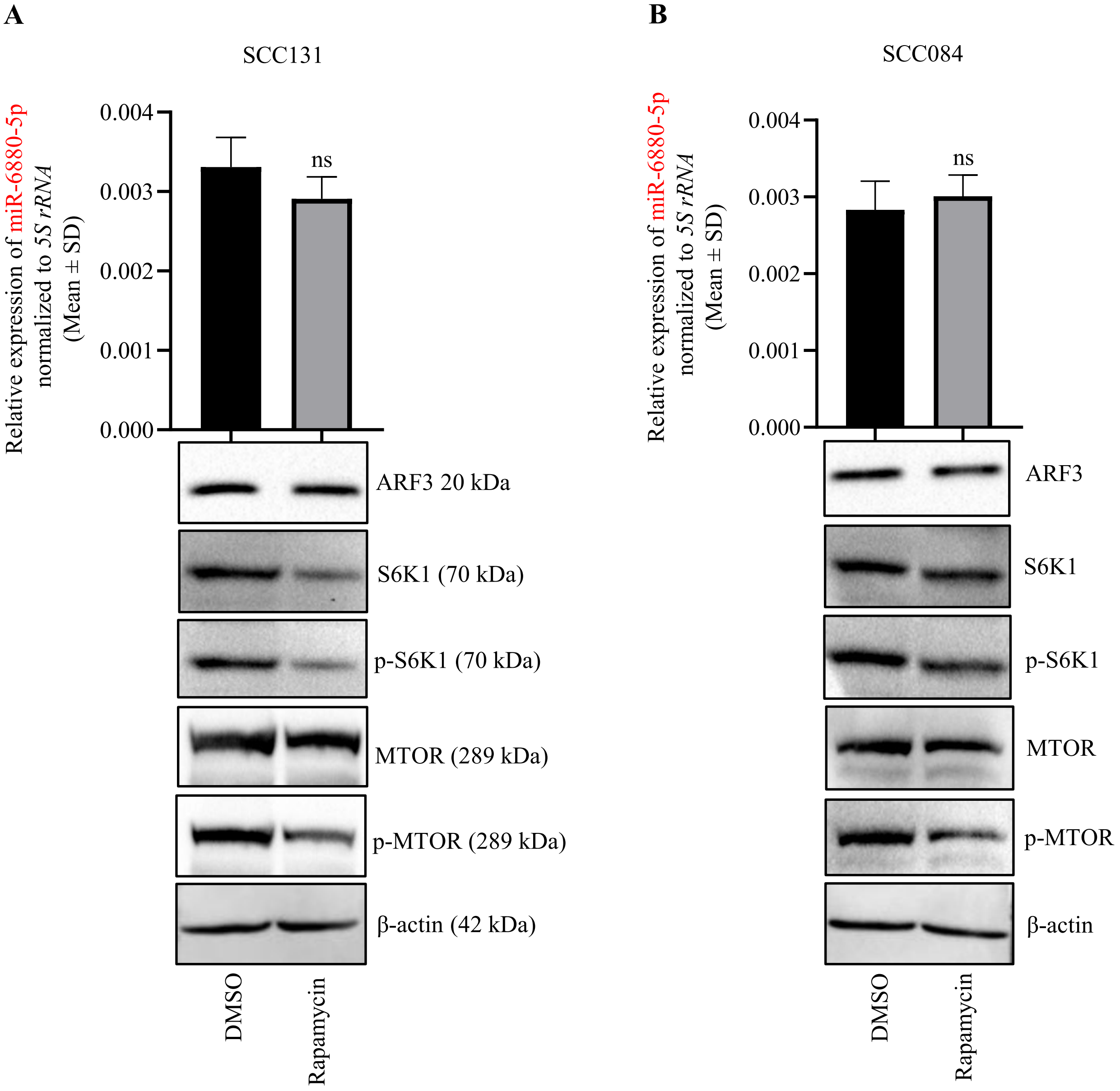


**Figure S16: TSC2-mediated regulation of miR-6880-5p and ARF3 expression is independent of MTORC1 function.** Note, the qRT-PCR analysis revealed that the treatment of (A) SCC131 and (B) SCC084 cells with rapamycin does not alter the transcript level of miR-6880-5p compared to those treated with the vehicle control DMSO. Further, the protein level of ARF3 also does not show any change in SCC131 and SCC084 cells upon the rapamycin treatment compared to those treated with the vehicle control DMSO. The Western blot analysis shows the effective inhibition of MTORC1, as evidenced by a marked reduction in the level of phosphorylated MTOR (p-MTOR), while the total MTOR protein level remains unchanged. Furthermore, the level of p-S6K1 is reduced and the level of total S6K1 is unaffected in cells treated with rapamycin compared to those treated with the vehicle control DMSO. Each bar is an average of 3 technical replicates.

**Supplementary Table S1. The list of the putative gene targets of miR-6880-5p predicted by miRNA target prediction tools.**

| S.No. | TargetScan Human8.0 | miRDB | microT-CDS | miRWalk |
| --- | --- | --- | --- | --- |
| **1.** | ***HPCAL1**** | ***HPCAL1**** | ***HPCAL1**** | ***HPCAL1**** |
| **2.** | ***GAS7**** | ***GAS7**** | ***GAS7**** | ***GAS7**** |
| **3.** | ***HOXA9**** | ***HOXA9**** | ***HOXA9**** | ***HOXA9**** |
| **4.** | ***ARF3**** | ***ARF3**** | **-** | ***ARF3**** |
| **5.** | *HDAC2* | *MCCC1* | *AIM2* | *ADAMTS2* |
| **6.** | *AIM2* | *HDAC2* | *POU2F3* | *COPS7B* |
| **7.** | *LHPP* | *VDR* | *MCCC1* | *CCR9* |
| **8.** | *VDR* | *AIM2* | *CRY2* | *CRY2* |
| **9.** | *FOXP4* | *ACTN1* | *SOX5* | *POU2F2* |
| **10.** | *SPINK5* | *NTM* | *CCR9* | *CUL3* |

*The genes highlighted in bold are chosen as putative gene targets of miR-6880-5p and selected for further experimental validation.

*Abbreviations:* *HPCAL1*, Hippocalcin-like 1; *VDR*, Vitamin D Receptor; *ARF3*, ADP-ribosylation factor 3; *HDAC2*, Histone Deacetylase 2; *GAS7*, Growth Arrest-Specific 7; *HOXA 9*, Homeobox A9; *LHPP*, Phospholysine phosphohistidine inorganic pyrophosphate phosphatase; *AIM2*, Absent In Melanoma 2; *MCCC1*, Methylcrotonoyl-CoA Carboxylase 1; *ADAMTS2*, ADAM Metallopeptidase with Thrombospondin Type 1 Motif 2; *POU2F3*, POU Class 2 Homeobox 3; *COPS7B*, COP9 Signalosome Subunit 7B; *LHPP*, Phospholysine Phosphohistidine Inorganic Pyrophosphate Phosphatase; *CRY2*, Cryptochrome Circadian Regulator 2; *FOXP4*, Forkhead Box P4; *ACTN1*, Actinin Alpha 1; *SOX5*, SRY-Box Transcription Factor 5; *POU2F2*, POU Class 2 Homeobox 2; *SPINK5*, Serine Peptidase Inhibitor Kazal Type 5; *NTM*, Neurotrimin; *CCR9*, C-C Motif Chemokine Receptor 9; and, *CUL3*, Cullin 3.

#### Supplementary Table S2: Details of constructs generated in the present study.

| Construct | Cloning vector | Primer sequence (5’ to 3’) | Amplicon size (bp) | Annealing temp. (ºC) |
| --- | --- | --- | --- | --- |
| p-Pr-MIR6880-F1 | pGL3-Basic | F: GTATACGCGTTTTTCTGAATTAGATGGTAAGATGCTTG<br>*Mlu* I<br>R: TACGAAGCTTTGGCGAGGAAGGCATGGCCGGTG<br>*Hind* III | 499 | 56 |
| p-Pr-MIR6880-F2 | pGL3-Basic | F: ATTGACGCGTGTGGATGGGTGGTCAGTAGGAG<br>*Mlu* I<br>R: GACTAAGCTTCATGCAATTTGCTTAGTGGCGAG<br>*Hind* III | 3031 | 60 |
| p-Pr-NCOR2 | pGL3-Basic | F: GTATACGCGTAGAAACTCGGCGTCGCGCCCAAG<br>*Mlu* I<br>R: TACGAAGCTTCCCGAGAGCGCCAACTCGGGAG<br>*Hind* III | 602 | 58 |
| pmiR-6880 | pcDNA3-EGFP | F: GCTAAAGCTTGTCAAACCATGACGCACAGAGTC<br>*Hind* III<br>R: TAGCCTCGAGAGCAAGACGGGCTCCATGAGG<br>*Xho* I | 284 | 56 |
| pARF3 | pcDNA3.1(+) | F: TAGCAAGCTTATGGGCAATATCTTTGAAAC<br>*Hind* III<br>R: TGCAGGATCCTCACTTCTTGTTTTTGAGCTGA<br>*Bam* HI | 546 | 54 |
| p3’UTR-S | pMIR-REPORT$^{TM}$ | F: TGCAGGATCCCATGGAAATTGCACGGGCCTCTC<br>*Bam* HI<br>R: TACCGAATTCGACCCATCCAACCCCTAAGATCAG<br>*Eco* RI | 687 | 56 |
| p3’ UTR-M | pMIR-REPORT$^{TM}$ | F: TTCCTTGTACTCTTTCTTCTTAGGGCTGGA<br>R: TCCAGCCCTAAGAAGAAAGAGTACAAGGAA | 680 | 54 |

*Abbreviations*: F, forward primer; R, reverse primer; bp, base pair; and, temp., temperature.

#### Supplementary Table S3: Details of constructs generated by site-directed mutagenesis in the present study.

| Construct | Template vector | Primer sequence (5’ to 3’) |
| --- | --- | --- |
| p3’ UTR-M | pMIR-REPORT$^{TM}$ | F: TTCCTTGTACTCTTTCTTCTTAGGGCTGGA<br>R: TCCAGCCCTAAGAAGAAAGAGTACAAGGAA |

*Abbreviations*: F, forward primer; R, reverse primer; bp, base pair; and, temp., temperature

**Supplementary Table S4: Details of *TSC2* siRNAs used in the present study.**

| **Sl. no.** | siRNAs | siRNAs sequence (5’ to 3’) |
| --- | --- | --- |
| 1. | ON-TARGET plus™ NON-TARGETING Pool (Mock siRNAs),<br>5 nmol<br><br>Cat# D-001810-10-05 | TGGTTTACATGTCGACTAA<br>TGGTTTACATGTTGTGTGA<br>TGGTTTACATGTTTTCTGA<br>TGGTTTACATGTTTTCCTA |
| 2. | ON-TARGET plus™ Human TSC2 (7249) siRNA-SMART Pool, 5 nmol<br><br>Cat# L-003029-00-0005 | GGAATGTGGCCTCAACAAT<br>GGATTACCCTTCCAACGAA<br>CGAACGAGGTGGTGTCCTA<br>GCATTAATCTCTTACCATA |

**Supplementary Table S5: Details of primers used in qRT-PCR.**

| Gene | Sequence (5’ to 3’) | Amplicon Size (bp) | Annealing temp. (ºC) |
| --- | --- | --- | --- |
| *GAPDH* | F: GAAGGGTGAAGGTCGGAGTC<br>R: GAAGATGGTGATGGGATTTC | 226 | 60 |
| *MIR6880*<br>(miR-6880-5p) | RT6-miR-6880-5p:<br>TGTCAGGCAACCGTATTCACCGTGAGTGGTGAGCTG<br>Short-miR-6880-5p:<br>CGTCAGATGTCCGAGTAGAGGGGGAACGGCGTGGTG<br>GAGGAAGAGGGCAG<br>MP-F: TGTCAGGCAACCGTATTCACC<br>MP-R: CGTCAGATGTCCGAGTAGAGG | 83 | 58<br>58<br>58 |
| *MIR6880*<br>(miR-6880-3p) | RT6-miR-6880-3p:<br>TGTCAGGCAACCGTATTCACCGTGAGTGGTCTGGGG<br>Short-miR-6880-3p:<br>CGTCAGATGTCCGAGTAGAGGGGGAACGGCGCCGC<br>TTCTCTCCTCCCC<br>Mp-fw: TGTCAGGCAACCGTATTCACC<br>Mp-rev: CGTCAGATGTCCGAGTAGAGG | 82 | 60 |
| *TSC2* | F: CCGTCTTCCACATCGCCACCCTG<br>R: ACGATCACGTGGACAAAGTTGAACTG | 168 | 60 |
| *5S rRNA* | F: GCCCGATCTCGTCTGATCT<br>R: AGCCTACAGCACCCGGTATT | 93 | 60 |
| *NCOR2* | F**:** AGCTGCAGGAGCGCATGCAGAG<br>R**:** GTACAGCATGGGCGGGATCACG | 160 | 58 |
| *ARF3* | F: CACCCAAGGGTTGATATTTGTG<br>R: CAAAGACAAGGAGTACAGCATC | 148 | 56 |
| *HPCAL1* | F: GCCTGGTCTCTGGTGTAGTCG<br>R: GTGGGGCAGTCCTTGAGGAAG | 145 | 58 |
| *HOXA9* | F: CGATCCCAATAACCCAGCAGC<br>R: CTCGGTGAGGTTGAGCAGTCG | 142 | 56 |
| *GAS7* | F: GAGCTCTCTGCCTCCAACAGTG<br>R: GCTCTGCTTTTTGCTTGGCGATG | 146 | 60 |
| *EREG* | F: ACAACTGTGATTCCATCATGTATCC<br>R: CTACACTTTGTTATTGACACTTGAGC | 109 | 62 |

*Abbreviations*: F, forward primer; R, reverse primer; bp, base pair; and, temp., temperature.

### Supplementary Table S6: Details of antibodies used in the present study.

#### Primary Antibodies

| Sl. no. | Antibody | Dilution used | Expected band size | Catalog # | Manufacturer |
|---|---|---|---|---|---|
| 1. | Anti-TSC2 (Rabbit) | 1:10,000 | 200 kDa | ab52936 | Abcam, Cambridge, UK |
| 2. | Anti-Phospho TSC2 Ser 939 (Rabbit) | 1:1,000 | 200 kDa | ab52962 | Abcam, Cambridge, UK |
| 3. | Anti-ARF3 (Rabbit) | 1:1,000 | 20 kDa | PA5-21607 | Thermo Fisher Scientific, Waltham, MA, USA |
| 4. | Anti-β actin (Mouse) | 1:10,000 | 42 kDa | A5441 | Sigma-Aldrich, St. Louis, MO, USA |
| 5. | Anti-Total S6K1 (Rabbit) | 1:1,000 | 70 kDa | 9202S | Cell Signaling Technology, Danvers, USA |
| 6. | Anti-Phospho S6K1 Thr 389 (Rabbit) | 1:1,000 | 70 kDa | 9205S; 9234S | Cell Signaling Technology, Danvers, USA |
| 7. | Anti-Total AKT (Rabbit) | 1:1,000 | 60 kDa | 4685S | Cell Signaling Technology, Danvers, USA |
| 8. | Anti-Phospho AKT Ser 473 (Rabbit) | 1:1,000 | 60 kDa | 4060S | Cell Signaling Technology, Danvers, USA |
| 9. | Anti-H3 (Rabbit) | 1:10,000 | 17 kDa | 4620S | Cell Signaling Technology, Danvers, USA |
| 10. | Anti-GAPDH (Mouse) | 1:25,000 | 37 kDa | G8785 | Sigma-Aldrich, St. Louis, MO, USA |

#### Secondary antibodies

| Sl. no. | Antibody | Dilution used | Catalog # | Manufacturer |
|---|---|---|---|---|
| 1. | Anti-goat IgG HRP-conjugated | 1:2,500 | 105502 | Bangalore Genei, Bangalore, India |
| 2. | Anti-rabbit IgG HRP-conjugated | 1:2,500 | 105499 | Bangalore Genei, Bangalore, India |

*Abbreviation:* kDa, kilo Dalton

**Supplementary Table S7: List of primers used in the ChIP assay for *NCOR2* and *EREG* promoters.**

| Primer name | Sequence (5’ to 3’) | Amplicon size (bp) | Annealing temp. (ºC) |
|---|---|---|---|
| NCOR2R1 | F: CGGCACCGCCACTTGCCTGAG<br>R: TCCCCGGATCCCCCGGAAGC | 150 | 56 |
| NCOR2R2 | F: CCAACTTGCGGGCCGGGGACC<br>R: CAGGCAAGTGGCGGTGCCGATC | 122 | 58 |
| NCOR2R3 | F: GAGCGCGGAGCCGCGGGCAG<br>R: CTGGGTCCCCGGCCCGCAAG | 123 | 60 |
| NCOR2R4 | F: GAGGCCGAGCCACCGCCTCC<br>R: CTGCCCGCGGCTCCGCGCTC | 122 | 58 |
| *EREG* Promoter | F: GTAAGTCACACGCACAGCTCTCC<br>R: CTTGGTTTGCTTTGTGGGGTCAC | 140 | 56 |

Abbreviations: F, forward primer; R, reverse primer; bp, base pair; and, temp., temperature.
